# Conserved herpesvirus motifs converge on peripheral self-peptides across HLA diversity

**DOI:** 10.64898/2026.12.07.771810

**Authors:** Amir Asiaee, Elizabeth J. Phillips, Simon A. Mallal

**Affiliations:** Department of Biostatistics, Vanderbilt University Medical Center, Nashville, TN, USA; Department of Biomedical Informatics, Vanderbilt University Medical Center, Nashville, TN, USA; Division of Infectious Diseases, Department of Medicine, Vanderbilt University Medical Center, Nashville, TN, USA; Institute for Immunology and Infectious Diseases, Murdoch University, Murdoch, WA, Australia

**Keywords:** human herpesviruses, molecular mimicry, HLA class I polymorphism, ERAP1, ERAP2, antigen presentation, immunopeptidomics, trans-ethnic immunogenetics, submodular optimization

## Abstract

Herpesviruses sustain lifelong CD8^+^ T-cell memory, yet immune-mediated diseases affecting the same tissues associate with different HLA alleles across populations. Peptide regions dominating T-cell receptor contacts across 13 structures retain 99.3% mean identity across clinical isolates of seven human herpesviruses. Among 21,497 HLA-eluted self-peptides from six benign peripheral organs, 10.6%–14.0% per organ share central four-residue motifs and predicted HLA restriction with herpesvirus peptides. Disease-associated HLA alleles with similar pockets are predicted to present identical viral–self pairs, whereas divergent alleles often require up to three non-overlapping pairs from the same proteins. Across 2,693 genomes, joint carriage of *HLA-A*02:01* and functional *ERAP2* drops nearly nine-fold from Europeans to South Asians. In a 50-HLA human-cell benchmark, four complementary peptides raise multi-site coverage over four top-scoring peptides (75.1% to 80.6%; +0.3 points within single sites). Herpesvirus-associated mimicry thus converges at the protein rather than single-epitope level, guiding globally inclusive T-cell testing.

**Highlights:** • Herpesvirus mimicry motifs remain 99.3% conserved across clinical isolates

• Conserved viral motifs match 10.6%–14.0% of HLA-eluted self-ligands per organ

• Shared pockets or three-pair relays bridge reachable clinical HLA risk alleles

• Four-peptide panels lift pooled 50-HLA gene coverage (75.10% to 80.59%; +0.256 pp per mutation)

**In brief:** Asiaee et al. map conserved T-cell-facing motifs shared by herpesviruses and mass-spectrometry-eluted self-ligands across six human organs. Shared HLA pockets present a common viral–self pair, whereas divergent alleles are bridged across source-reachable risk sets by distinct non-overlapping pairs from the same proteins, guiding multi-peptide functional testing across populations.

**Graphical abstract:** Conserved human herpesviruses preserve T-cell receptor (TCR)-facing central epitopes (P4–P8; 99.3% mean identity across seven species) across clinical isolates and match exact central motifs (P4–P7) on 10.6%–14.0% of 21,497 mass-spectrometry-eluted class I self-ligands across six benign human organs. Per-allotype rank equalization separates clinical HLA risk sets into shared-pocket alleles bridged by one viral–self pair and divergent cross-locus alleles bridged by three-pair relays, while joint *HLA-A*02:01* and functional *ERAP2* carriage drops nearly nine-fold from Europeans to South Asians. In 50-HLA human-cell benchmarks, four-peptide diploid panels lift pooled mutated-gene donor reach by +5.50 percentage points over peak-score ranking (+0.256 points within single mutations).

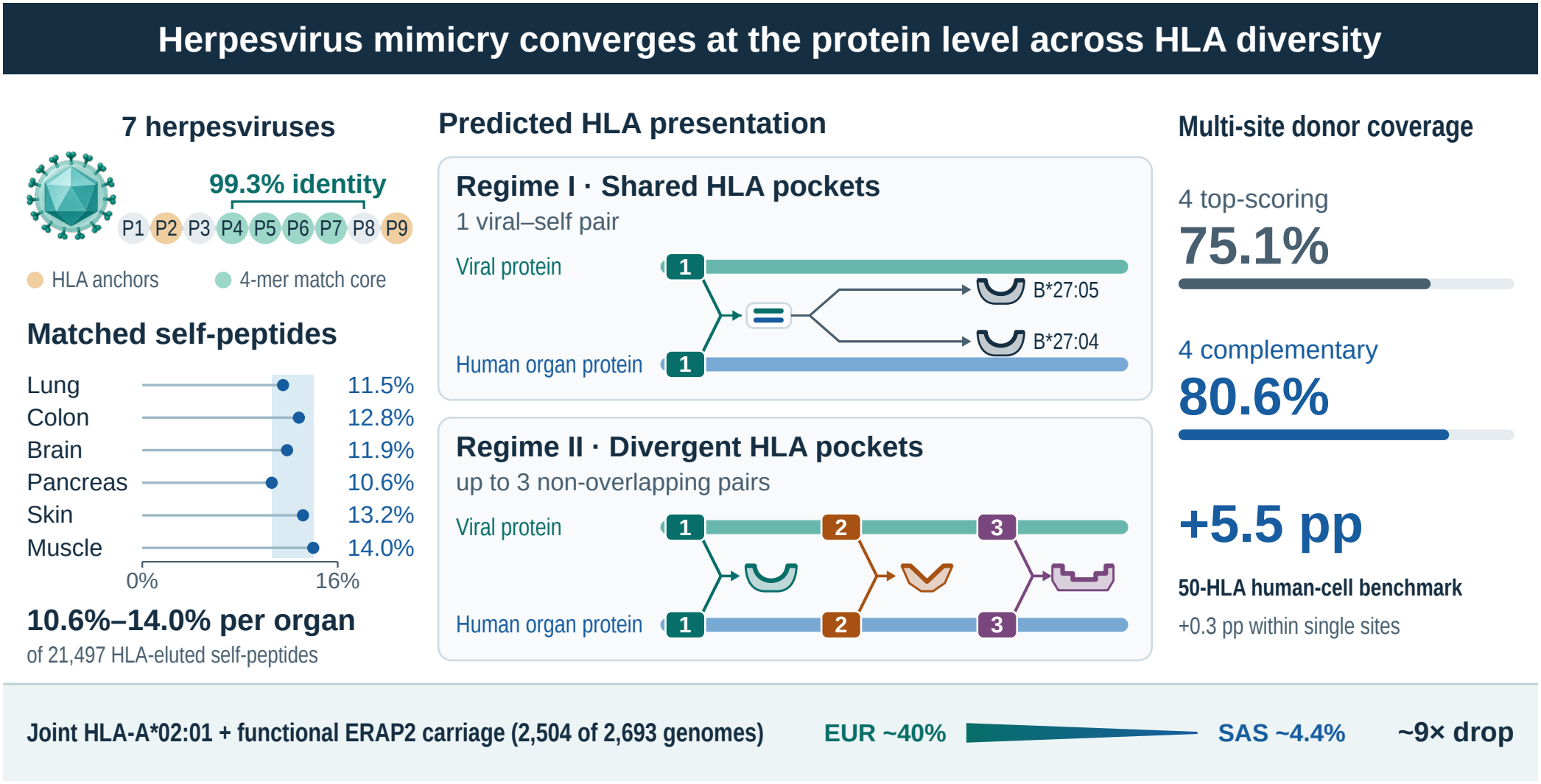

## Introduction

Nearly every adult carries multiple persistent human herpesviruses. These include herpes simplex viruses 1 and 2 (HSV-1, HSV-2), varicella-zoster virus (VZV), Epstein–Barr virus (EBV), human cytomegalovirus (HCMV), human herpesvirus 6B (HHV-6B), and Kaposi sarcoma-associated herpesvirus (KSHV). These viruses periodically reactivate and sustain high-frequency CD8^+^ T-cell memory throughout life [1–4]. Cross-reactive T-cell and antibody recognition between EBV and central nervous system antigens drives organ-specific pathology in multiple sclerosis [5–8]. Related peptide cross-recognition by T cells restricted to human leukocyte antigen (HLA) molecules—the cell-surface proteins that display peptides—has been implicated in type 1 diabetes [9–12] and *HLA-B*27*-associated spondyloarthritis [13]. Similar cross-recognition has also been implicated in severe cutaneous adverse reactions (SCARs) triggered by drug-altered HLA presentation [3, 14–18] and off-target tissue toxicities in engineered T-cell therapies [19, 20]. Echoing this broad self-reactivity, serum profiling of 2,052 individuals recently replicated 4,943 herpesvirus–autoantigen IgG associations spanning 106 human proteins across two cohorts and linked subsets to 76 chronic diseases [21].

For cytotoxic CD8^+^ T cells, viral–host cross-recognition must clear two highly polymorphic human genetic checkpoints [22–25]. First, inside the endoplasmic reticulum, polymorphic aminopeptidases 1 and 2 (ERAP1 and ERAP2, chromosome 5q15 [26, 27]) trim extra amino acids from the N-terminal ends of precursor peptides. This trimming generates mature ligands that are canonically nine amino acids long (nine-mers, positions P1 to P9), with efficiency governed by the flanking residues just upstream of P1 and by P1 itself [28–33]. Second, polymorphic HLA-A, HLA-B, and HLA-C class I molecules (chromosome 6p21) bind trimmed nine-mers whose anchor residues (mainly P2 and P9) fit their groove pockets. Groove binding exposes each peptide’s central positions to circulating T-cell receptors (TCRs) [34–36]. Human populations across Africa, Asia, Europe, and the Americas carry distinct HLA class I supertypes (allele groups sharing pocket preferences) and inherited *ERAP1* /*ERAP2* haplotypes that alter trimming activity. Consequently, many immune-mediated diseases associate with different HLA alleles across ancestries [14, 16–18, 37–41]. This creates a central biological tension: the viral exposures are nearly universal worldwide and the resulting autoimmune and drug-hypersensitivity syndromes strike the same peripheral organs across continents, yet the host HLA and ERAP gates required to display cross-reactive peptides are locally structured by ancestry. Because experimental epitope discovery and clinical trials have historically centered on a single European-enriched allele, *HLA-A*02:01* [42], it remains unclear how conserved herpesviruses bridge divergent global HLA and ERAP repertoires to the same human tissues—or how much global biology single-allele testing misses.

Resolving this tension requires closing three gaps in current mimicry analysis pipelines [43–48]. First, computational HLA presentation predictors [49–53] call binders using fixed percentile cutoffs calibrated against random proteomes. Because HLA-C grooves accept broader motifs than HLA-A or HLA-B, fixed cutoffs flag excess predicted nine-mers on HLA-C, skewing candidate lists toward HLA-C and creating an artificial coverage cushion that masks steep continental drops. Second, after matching viral and human amino-acid sequences, proteome-wide mimicry catalogs [46] rely largely on bulk RNA expression to infer whether each human protein is present in a target organ. Yet mRNA abundance does not establish that a specific self nine-mer is processed, loaded onto HLA class I, and physically displayed on benign organ cells—a gap that requires direct HLA mass-spectrometry (MS) elution data [51, 54–58]. Third, existing population coverage tools evaluate one epitope at a time from summary allele and haplotype frequencies [59–63]. As a result, they miss how multiple distinct viral–human nine-mer pairs from the same two proteins can hand off coverage across divergent HLA alleles, and they fail to track real person-level diploid genotypes—all six inherited class I alleles (two each at *HLA-A*, *HLA-B*, and *HLA-C*) together with diploid *ERAP1* /*ERAP2* variants [25, 64]—thereby overlooking joint HLA–ERAP bottlenecks across ancestries.

Here we map predicted viral–host class I co-presentation—where one HLA variant displays both a viral and a human nine-mer sharing central TCR-facing residues—from atomic structure to global human genotypes. We combine 13 crystal structures of TCRs bound to peptide–major histocompatibility complex (pMHC) class I molecules with 2,097,831 viral and human nine-mers. Those nine-mers span 12 reference viruses (seven herpesviruses plus five DNA and RNA comparators) and all proteins across the 20,414-protein human proteome sharing a central six-residue stretch (P3–P8) with them. We score 3,675 genes expressed across six benign peripheral organs (skin, brain, skeletal muscle, pancreas, colon, and lung) against 126 global HLA class I allotypes under per-allotype rank equalization. We selected these six organs because they span the primary target tissues of herpesvirus-linked autoimmunity, drug hypersensitivity, and off-target T-cell toxicity while offering matched pan-HLA class I mass spectrometry in the benign HLA Ligand Atlas [54]. In parallel, we compare strain conservation across clinical isolates from 15 viral species to contrast lifelong, slowly evolving herpesviruses against rapidly mutating acute and chronic RNA viruses and a compact persistent DNA virus (HPV-16). To ground these predictions experimentally, we analyze 21,497 MS-eluted self-ligands from those six benign organs alongside four isogenic *ERAP1* /*ERAP2* knockout or variant cell-line cohorts [28–31]. We also evaluate 2,693 1000 Genomes donors with diploid HLA and *ERAP1* /*ERAP2* genotypes [25]. Finally, we test multi-peptide selection out of sample across three contrasting experimental regimes—a 50-HLA human-cell surface display assay (ESCAPE-seq) [65], unfractionated autopsy tissue shotgun MS, and archival viral T-cell epitope pools—specifically chosen to separate multi-HLA panel gains from shotgun detection floors and historical *HLA-A*02:01* ascertainment bias. Compared with rapidly mutating RNA viruses, persistent herpesviruses retain near-invariant TCR-facing cores that match MS-eluted self-peptides across all six organs. Across human populations, viral–human protein pairs bridge HLA diversity either through shared binding pockets or through compact panels of three to four distinct peptides that hand off coverage across alleles (multi-peptide relays).

## Results

### Structural separation of groove anchors and TCR-facing central positions calibrates mimicry across conserved herpesviruses

To quantify how nine-mer peptide positions partition between polymorphic HLA groove anchoring and T-cell receptor (TCR) engagement, we measured heavy-atom contacts (*<* 4.5 Å; averaged across crystallographic copies) across 13 non-redundant crystal structures of *αβ* TCRs bound to HLA-A and HLA-B nine-mers, each representing one unique peptide (Figure 1A and Table S12). TCR contacts concentrated sharply on the solvent-exposed central band P4–P8, supplying 93.3% of all peptide–TCR heavy-atom contacts (92.2%–94.4% on leave-one-structure-out analysis) and 93.5% of side-chain contacts (Table S12). Within this band, P4 and P5 were strongly TCR-dominated, P6–P8 engaged both HLA and the TCR, and P3 contacted mainly the HLA groove. Narrowing to the central four-residue core P4–P7—which anchors our exact-match screen—still captured 75.3% of all TCR contacts. Extending to P3–P8 for initial candidate filtering captured 95.9%. By contrast, primary groove anchors P2 and P9 supplied only 1.3% of TCR contacts, with none from side chains. Nearly all intermolecular contacts at P2 and P9 (99.0%) engaged polymorphic HLA pockets rather than the TCR (Figure 1A and Table S12).

**Figure 1.**
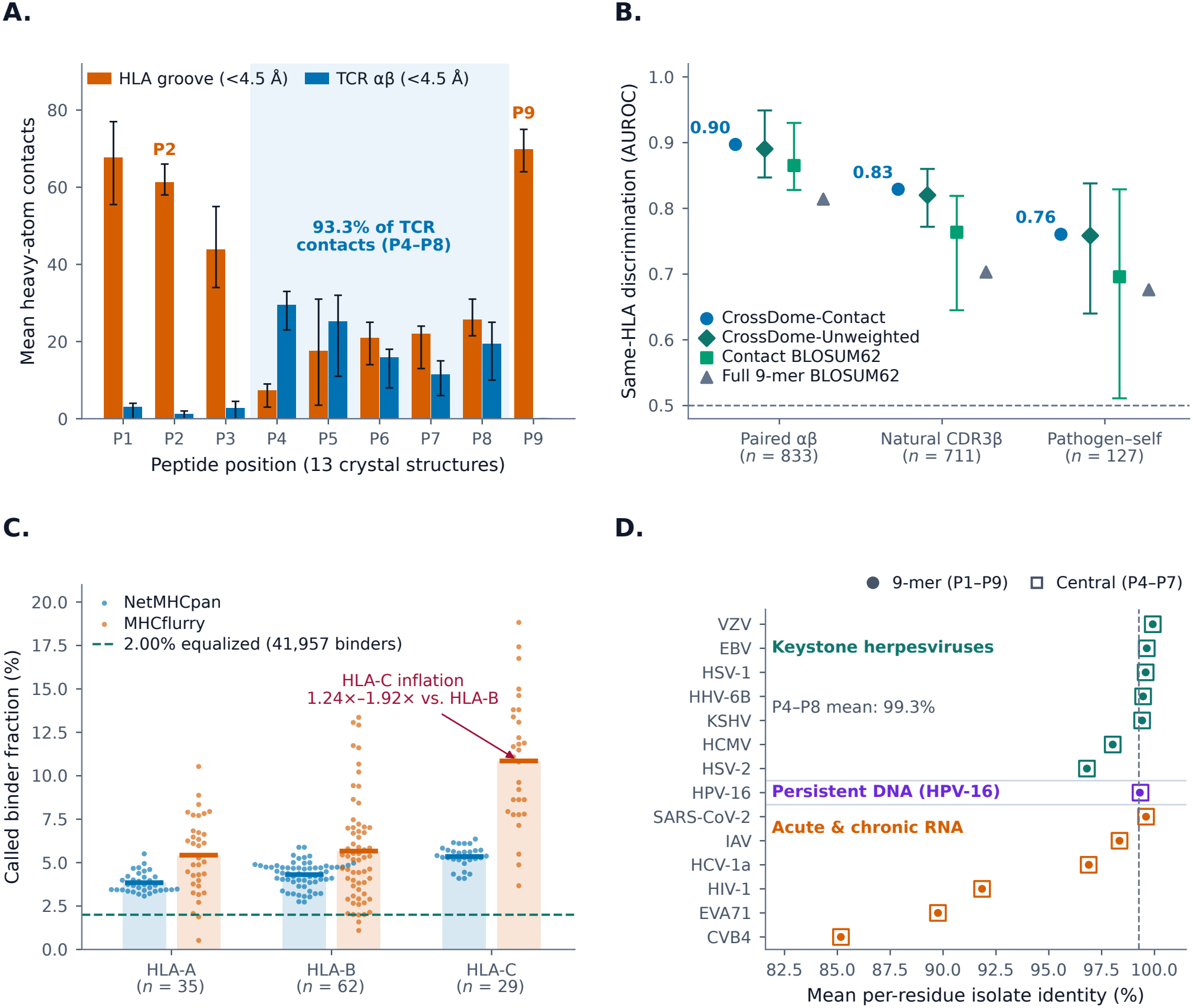
Three-dimensional TCR–pMHC contact geometry, per-allotype rank calibration, and multi-isolate herpesvirus permanence. **A.** Mean heavy-atom contacts (*<* 4.5 Å; whiskers show interquartile range) per peptide position with polymorphic HLA class I groove residues (burnt orange) versus *αβ* TCR chains (sapphire blue) across 13 non-redundant human class I nine-mer TCR–pMHC crystal structures (Table S12); shaded band marks solvent-exposed central positions P4–P8 (93.3% of all TCR contacts; P2/P9 anchors supply 99.0% HLA groove contacts and 1.3% of all TCR contacts). **B.** Same-HLA discrimination (AUROC) of clone-verified, sequence-divergent cross-reactive TCR pairs (≥ 3 substitutions) from IEDB comparing contact-weighted CrossDome, unweighted CrossDome, contact-weighted BLOSUM62, and full nine-mer BLOSUM62 across paired *αβ* (*n* = 833), natural CDR3*β* (*n* = 711), and natural pathogen–self (*n* = 127) tiers (whiskers show stored study-bootstrap 95% CIs for unweighted CrossDome and contact-weighted BLOSUM62; Table S8). **C.** Fraction of 2,097,831 nine-mers called at raw percentile ≤ 2.0% across 35 *HLA-A*, 62 *HLA-B*, and 29 *HLA-C* allotypes for NetMHCpan 4.2 and MHCflurry 2.2 (beeswarms and locus means) versus exact per-allotype empirical rank equalization (dashed teal line, 2.00% = 41, 957 binders per allotype). **D.** Matched-form clinical isolate conservation comparing mean per-residue identity across full nine-mers (P1–P9, filled circles) versus central cores (P4–P7, open squares) across seven human herpesviruses (dashed line, 99.3% equal-species P4–P8 mean in compatible windows), persistent DNA HPV-16, and six acute or chronic RNA viruses.

To test whether this structural division distinguishes functional cross-recognition, we analyzed 1,307 sequence-divergent nine-mer pairs (≥ 3 amino-acid substitutions) from the Immune Epitope Database (IEDB) [66]. In every pair, both peptides were recognized by the same human T-cell clone with a verified complementarity-determining region 3 *β* (CDR3*β*) sequence (251 clonotypes across 73 studies; Figure 1B and Table S8). We measured discrimination by area under the receiver operating characteristic curve (AUROC) against random non-cross-reactive IEDB nine-mer pairs meeting the same ≥ 3-substitution criterion. Unmatched random backgrounds artificially inflated shared P2/P9 anchors because cross-reactive pairs share the same HLA restriction. Matching background pairs on identical HLA restriction reduced anchor enrichment to 1.21× and favored central-position BLOSUM62 over full-length BLOSUM62 (Table S3). We next scored physicochemical similarity with CrossDome [45], weighting positions by central TCR contacts (P3–P8 peaking on P4–P6; P1, P2, and P9 set to zero; STAR Methods). Contact-weighted CrossDome outperformed both full-length and central-position BLOSUM62 and matched or exceeded unweighted CrossDome across overlapping verified subsets of peptide pairs (Figure 1B and Table S8). It reached 0.897 AUROC on peptide pairs recognized by paired-chain CDR3*αβ* clones (*n* = 833) and 0.829 on natural non-synthetic CDR3*β* pairs (*n* = 711). On natural human–pathogen pairs (*n* = 127), it reached 0.761 AUROC versus 0.759 unweighted (all comparator AUROCs in Figure 1B and Table S8). At the nominal 0.1% empirical random-pair cutoff, contact-weighted CrossDome captured 8 versus 2 unweighted human–pathogen hits (paired exact *p* = 0.0703). However, this tail separation narrowed (3 versus 0 hits, *p* = 0.25) once background HLA proportions were reweighted to match *HLA-A*02:01* -rich positives (Table S8). Central TCR-contact positions thus distinguish functional cross-recognition once HLA restriction is controlled, while *in vitro*-expanded clones test TCR binding capability rather than *in vivo* physiological relevance.

To scale this screen across global HLA diversity while equalizing predicted binder rates across loci, we scored 2,097,831 unique viral and human nine-mers across 126 class I allotypes. These spanned *HLA-A*, *HLA-B*, and *HLA-C* (115 distinct binding-pocket pseudosequences; Figure 1C). Peptides were drawn from 12 reference viruses and all human proteins sharing a central six-mer (P3–P8) with them (STAR Methods). The reference panel comprised the seven herpesviruses plus human papillomavirus 16 (HPV-16), coxsackievirus B4 (CVB4), enterovirus A71 (EVA71), influenza A, and SARS-CoV-2. Inside this pool, we paired viral and human nine-mers sharing identical central four-residue cores (P4–P7; six-residue P3–P8 robustness check in Table S2; cross-predictor summary in Table S9). Because this six-mer-enriched pool differs from random proteomes and HLA-C grooves accept broader, lower-information motifs than HLA-A or HLA-B [51, 52, 67], standard nominal top-2% cutoffs inflated raw HLA-C calls. Relative to *HLA-B*, raw cutoffs flagged 1.24× as many binders per *HLA-C* allotype in NetMHCpan 4.2 [53]. In MHCflurry 2.2 [49], raw cutoffs flagged nearly twice as many (1.92×), with comparable excesses over *HLA-A* (Figure 1C and Table S11). Locking every allotype to its exact empirical top 2.0% (41,957 binders per allotype) equalized predicted binder counts across all allotypes. To match the six peripheral organs profiled by mass spectrometry below, we defined a 3,675-gene six-organ panel. This panel formed the union of the top 1,000 expressed six-mer-matched genes per organ across skin, brain, skeletal muscle, pancreas, colon, and lung (STAR Methods). Pairing this panel with the reference viruses under rank equalization yielded 161,355 predicted viral–human nine-mer pairs sharing an identical P4–P7 core and at least one predicted presenting allotype. Those pairs spanned 155,475 protein pairs in NetMHCpan (139,323 nine-mer pairs in MHCflurry).

To compare the durability of viral mimicry substrates across persistent and rapidly mutating pathogens, we quantified per-residue clinical isolate identity across 15 viral species—seven herpesviruses, HPV-16, and seven acute or chronic RNA viruses (Figure 1D). Despite lifelong CD8^+^ T-cell surveillance, circulating herpesvirus strains remained nearly invariant across both HLA anchors and TCR-facing cores. Within every species, full nine-mer (P1–P9) and central-core (P4–P7) identity tracked tightly on the same aligned windows, consistent with broad sequence constraint. Across the seven herpesviruses, isolate identity ranged from 96.8% (HSV-2) to 99.9% (VZV), averaging equally across species to 99.3% across P4–P8 and at P2/P9 anchors. Overall, 95.9% of herpesvirus mimicry windows met ≥ 95% average identity in both bands. Across evaluable species–peptide records, 78.4% were completely invariant across P4–P8 (Figure 1D). Moreover, these conserved proteomes harbor extensive confirmed human CD8^+^ T-cell reactivity. IEDB catalogs 689 distinct herpesvirus epitope sequences, nearly half of which (331) fall inside mimicry pairs. By contrast, acute enteroviruses (coxsackievirus B4 and enterovirus A71) and chronic RNA viruses (HIV-1 and hepatitis C virus genotype 1a) diverged markedly across isolates. Mean identity was lowest in coxsackievirus B4 (85.2%). (SARS-CoV-2 remained highly conserved across its large non-structural polyprotein owing to recent human emergence and viral RNA proofreading, but causes acute rather than lifelong reactivating infection.) Across all analyzed RNA-virus windows, only 71.5% met the ≥ 95% two-band threshold (versus 95.9% in herpesviruses; Figure 1D). Persistent DNA herpesviruses thus combine lifelong reactivation with near-invariant TCR-facing cores, setting them apart from drifting RNA viruses [1, 68].

### Conserved herpesvirus motifs match HLA-eluted peripheral self-ligands across six human organs

To measure how extensively conserved herpesvirus central motifs appear on human class I self-peptides physically presented in benign peripheral organs, we analyzed 51 pan-HLA class I (W6/32) mass-spectrometry runs from the benign HLA Ligand Atlas across 13 donors and six peripheral organs (Figure 2A and Table S4) [54]. Restricting to unmodified nine-mers yielded a six-organ union of 21,497 distinct human self-ligands. Individual organ catalogs ranged from 2, 550 in skeletal muscle to 15, 974 in lung (donor counts and organ totals in Figure 2A and Table S4).

**Figure 2.**
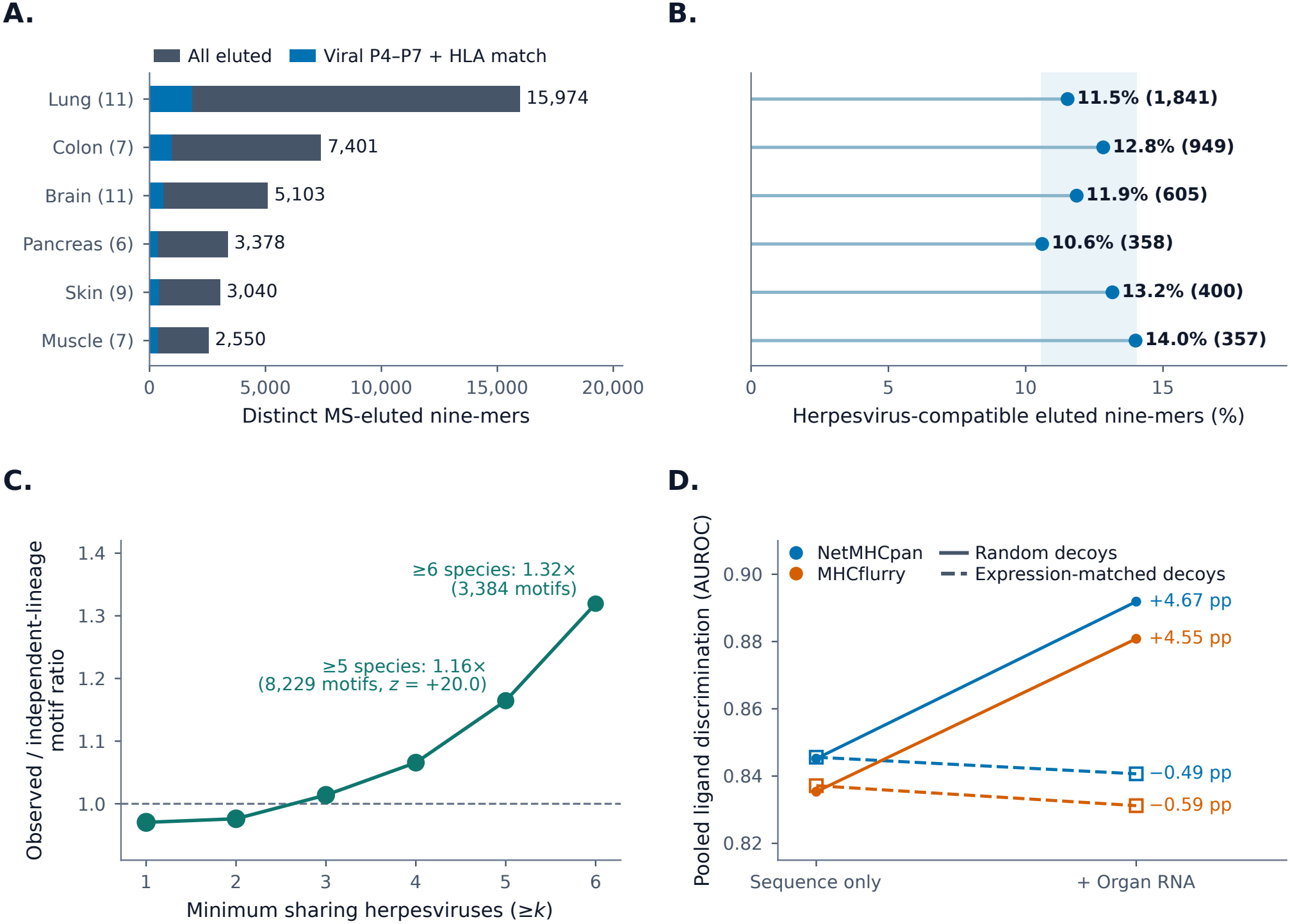
Six-organ peripheral class I ligand elution, herpesvirus motif overlap, multi-herpesvirus convergence, and corresponding-organ RNA control. **A.** Distinct unmodified class I nine-mers eluted by pan-HLA (W6/32) mass spectrometry across six benign human organs in the HLA Ligand Atlas (PRIDE PXD019643; 51 runs across 13 donors; donor counts in parentheses; six-organ union = 21, 497; Table S4), with herpesvirus P4–P7 and predicted HLA-compatible subsets overlaid in blue. **B.** Percentage and count of eluted self nine-mers per organ matching a conserved herpesvirus central core (P4–P7) and shared rank-equalized predicted HLA allotype (shaded band marks the 10.6%–14.0% cross-organ range; organ MS measures human ligand elution only). **C.** Observed-to-independent-lineage motif enrichment across nested minimum-species thresholds (≥ 1 to ≥ 6 herpesviruses) in the rank-equalized 3,675-gene six-organ predicted binder catalog (8,229 motifs at ≥ 5 species, 1.16×, *z* = +20.0; 3, 384 motifs at ≥ 6 species, 1.32×). **D.** Paired AUROC slopegraph comparing sequence-only HLA scoring versus adding corresponding-organ bulk RNA abundance across 35 HLA-typed peripheral specimens (1,499 observations from 3,419 NetMHCpan EL-filtered ligands; five decoys per positive), contrasting random decoys (+4.67 and +4.55 percentage points) against expression-matched decoys (−0.49 and −0.59 points).

Across every organ, herpesvirus-compatible matches accounted for 10.6%–14.0% of physically eluted human self-ligands (exact P4–P7 core plus at least one shared rank-equalized HLA allele; Figure 2A,B and Table S4). Per-organ shares spanned from pancreas (10.6%) through lung, brain, colon, and skin to skeletal muscle (14.0%; full counts in Figure 2B and Table S4). Because organ MS measures human self-ligand elution while viral compatibility is drawn from our six-mer-filtered six-organ screen (which has incomplete prediction coverage across the full eluted catalog), we next evaluated motif convergence within the 3,675-gene predicted six-organ binder catalog. Five or more herpesviruses converged on 8,229 human P4–P7 motifs (1.16× above 999 independent viral-lineage simulations, *z* = +20.0). That enrichment rose further to 1.32× across six or more species (Figure 2C).

Because our six-organ screen already focuses on expressed organ genes, we next asked whether adding bulk organ RNA abundance improves ligand separation once gene expression in the corresponding organ is matched. Excluding exact NetMHCpan 4.2 EL-positive, EL-background, and binding-affinity training records—plus nine-mers sharing an eight-mer with an EL-positive training peptide—retained 3,419 peripheral nine-mers (15.9% of 21,497; Table S4). Because this filter removed NetMHCpan training peptides, residual overlaps with MHCflurry 2.2 training data remained (STAR Methods and Table S4). Across 35 HLA-typed specimens (11 donors; 1,499 positive donor–organ–peptide observations), we paired each eluted peptide with five uneluted specimen-ligand-excluded background nine-mers from the 3,675-gene panel (Figure 2D and Table S4). Background peptides were sampled either at random or within matching organ-expression bins. Sequence-only NetMHCpan 4.2 achieved 0.845 pooled AUROC against random background peptides and 0.846 against expression-matched peptides, with closely concordant MHCflurry performance (Figure 2D). Adding log-transformed bulk RNA abundance from the specimen’s own organ [51, 56–58] lifted pooled AUROC by +4.67 percentage points in NetMHCpan (+4.55 in MHCflurry) against random background peptides. Matching background peptides within corresponding-organ expression bins erased that gain (−0.49 and −0.59 points; Figure 2D). Once organ expression is matched, sequence-based HLA presentation scoring separates eluted self-peptides without further gain from bulk transcript abundance.

### Single-allele HLA-A*02:01 selection creates steep coverage drops across continents while clinical risk sets split into two bridging regimes

To evaluate how conserved herpesvirus–tissue mimicry pairs span divergent continental *HLA-A*, *HLA-B*, and *HLA-C* repertoires, we measured six-allele diploid donor coverage across 2,693 1000 Genomes donors spanning five continental superpopulations and 26 populations [25, 64]. We cross-checked these estimates against 16 regions in the Allele Frequency Net Database (AFND) [59, 61]. Diploid coverage is the share of donors carrying at least one of their six inherited HLA class I alleles predicted to co-present a viral–self pair. Conservative lower and upper bounds account for ambiguous, untyped, or out-of-panel alleles (STAR Methods; Document S1). Under rank equalization across 155,475 viral–human protein pairs, removing HLA-C inflation exposed a steep continental cliff whenever follow-up focused on a single *HLA-A*02:01* peptide pair (Figure 3A). We picked the strongest *HLA-A*02:01* pair per compatible protein pair while crediting presentation by any of a donor’s six alleles. That choice yielded a mean lower-bound coverage of 56.7% in Europeans and 54.5% in Admixed Americans. Coverage fell by 15.3 percentage points in East Asians (41.4%),

**Figure 3.**
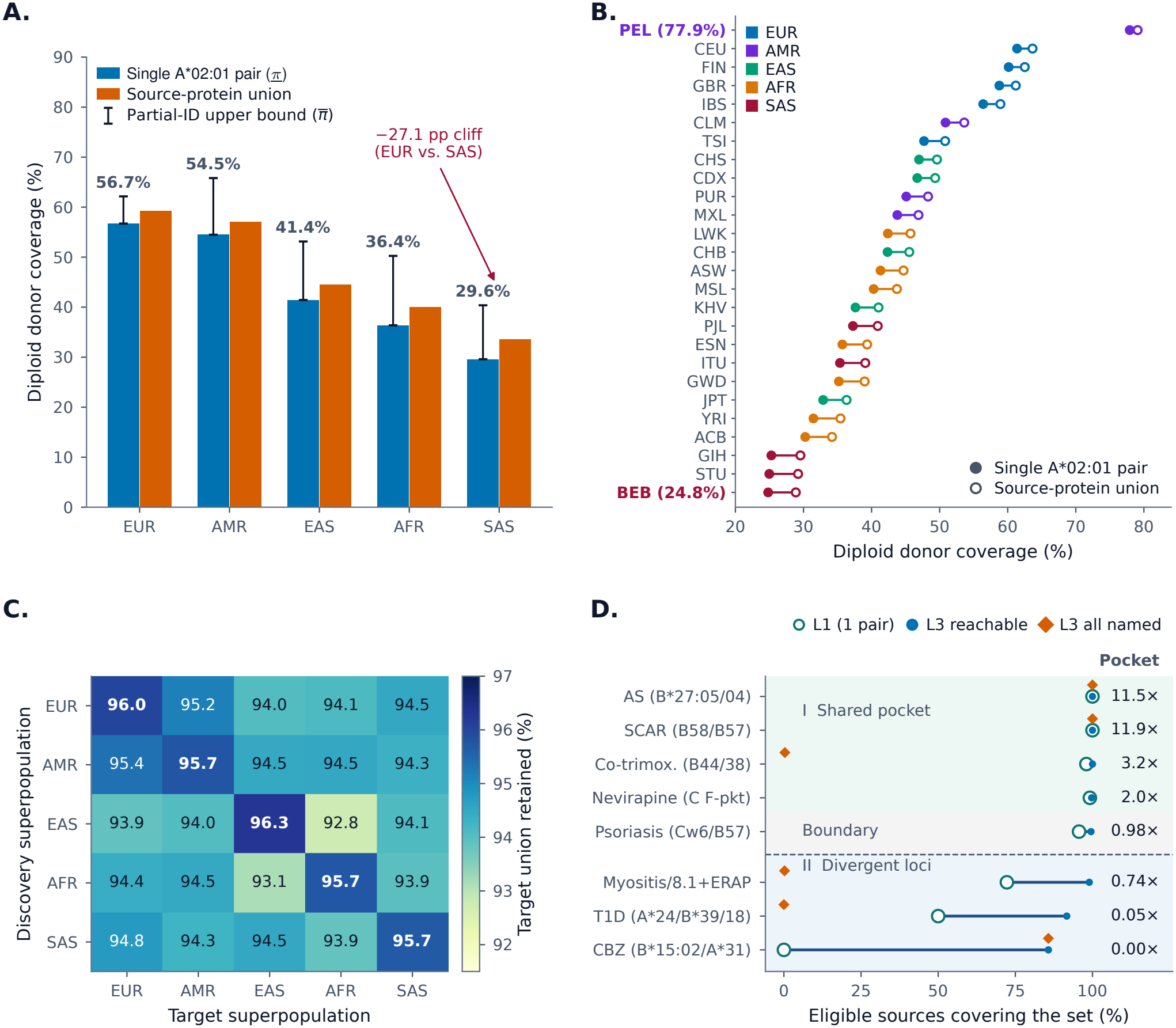
Rank-equalized continental HLA-A*02:01 coverage cliffs and two-regime bridging across eight clinical HLA risk sets. **A.** Side-by-side diploid donor coverage across 2,693 1000 Genomes donors in five superpopulations under per-allotype rank equalization (top 2.0% per allotype, NetMHCpan 4.2) for *HLA-A*02:01* -compatible protein pairs, comparing a single *HLA-A*02:01* pair (*<u>π</u>*, blue; brackets show conservative upper bounds *π̄*) against full source-protein union coverage (orange; −27.1 pp EUR vs. SAS cliff). **B.** Single-pair *HLA-A*02:01* coverage (filled circles) versus source-protein union coverage (open circles) across all 26 individual 1000 Genomes populations from BEB (24.8%) to PEL (77.9%), colored by superpopulation. **C.** Five-by-five cross-ancestry retention matrix showing the share of a target superpopulation’s source-protein union coverage retained when selecting one optimal nine-mer pair per protein pair in the discovery superpopulation. **D.** Two-regime clinical bridging across eight published HLA risk sets grouped into Regime I (shared pocket), boundary (psoriasis), and Regime II (divergent loci), connecting Level 1 (one pair, open teal circles) to Level 3 (up to three non-overlapping pairs across reachable alleles, filled blue circles), alongside Level 3 all-named-allele shares (orange diamonds where available) and right-hand pocket-sharing enrichment (11.5× to 0.00×; Table 1).

**Table 1.**
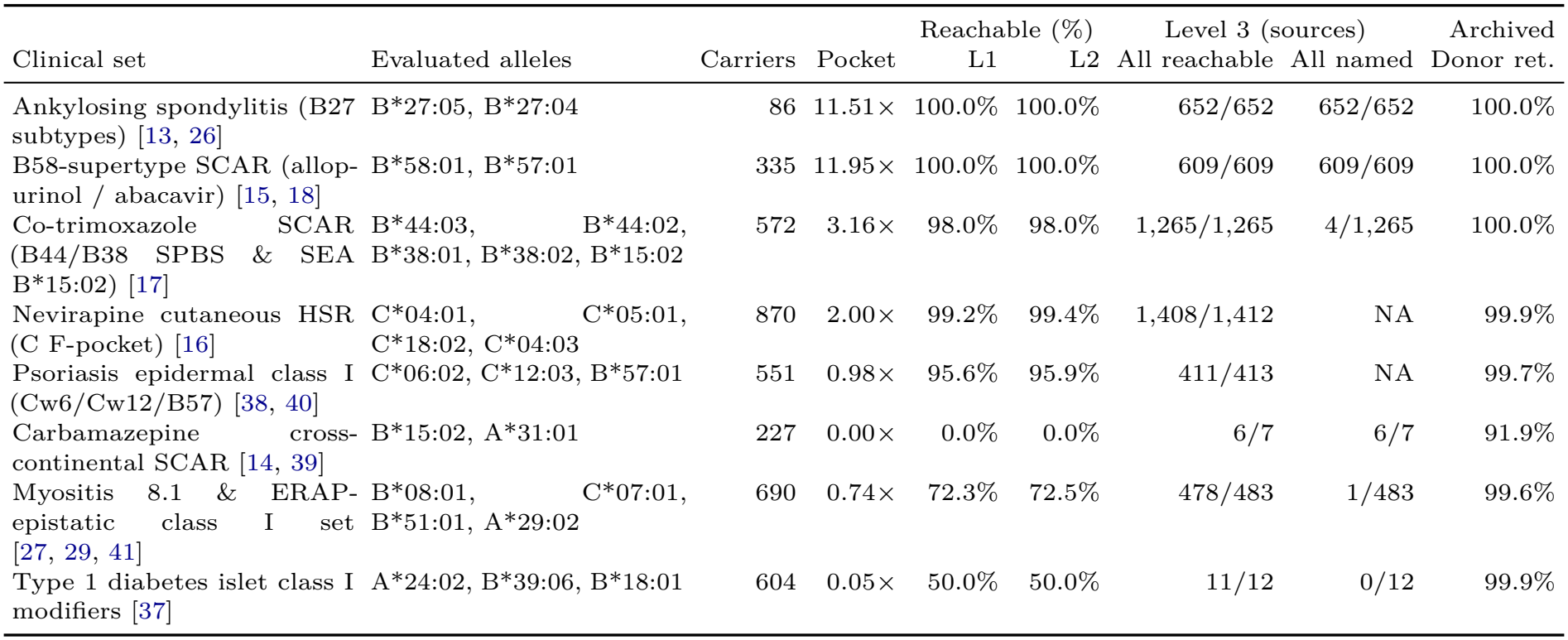
Clinical HLA set coverage across eligible source pairs. Each row includes all source pairs reaching at least two listed alleles under the archived NetMHCpan 2% equalization. Levels 1 and 2 give percentages covering all reachable alleles with one exact pair or one central motif. Level 3 uses up to three non-overlapping pairs. Its two columns count sources covering every allele reachable by that source and every listed allele, respectively. Both use the same eligible-source denominator. NA indicates an unavailable full-set count. Carriers count donors with a certain allele after correcting the HLA parser. Donor retention is the archived level-3 mean fraction of source-reachable risk carriers retained, using the original donor calls. Pocket enrichment compares family and locus-matched background Jaccard similarities. C*18:02 proxies C*18:01; in co-trimoxazole SCAR, B*15:02 reflects Southeast Asian SJS/TEN meta-analyses rather than the B44/B38 SPBS cluster (where B*13:01 sits) [17]; in the myositis/ERAP comparator, C*07:01 is included as the canonical 8.1 ancestral haplotype partner of myositis-associated B*08:01 [41]; four-digit alleles represent common subtypes where source studies reported two-digit loci [37, 38].

20.3 points in Africans (36.4%), and 27.1 points in South Asians (29.6%; cohort sizes in STAR Methods). This decline was sharper than in uncalibrated predictions cushioned by inflated HLA-C binder rates (63.5% in Europeans versus 42.4% in South Asians; Table S11). Across individual populations, single-pair *HLA-A*02:01* coverage spanned more than three-fold, from 24.8% in Bengalis from Bangladesh (BEB) to 77.9% in Peruvians from Lima (PEL; Figure 3B). On those same *HLA-A*02:01*-compatible protein pairs, adding other candidate viral–self nine-mer pairs from the same two proteins (sibling peptide pairs) lifted mean lower-bound combined donor coverage across all candidates in the protein pair (source-union coverage) across South Asian, African, and East Asian cohorts to 33.6%–44.5%. That recovery engaged regional *HLA-A*, *HLA-B*, and *HLA-C* allotypes such as *HLA-A*24:02* and *HLA-B*58:01* (Figure 3A,B and Table S11).

We next tested whether lifting the *HLA-A*02:01* restriction and selecting one optimal peptide pair per protein pair covers all global populations equally well. Across all 155,475 protein pairs and every discovery-to-target superpopulation pair, picking the single best pair in one superpopulation lost at most 0.50 percentage points relative to each target’s own optimum. The largest drop occurred when transferring African selections to East Asians. Those single pairs retained 92.8%–96.3% of each target cohort’s full protein-pair union coverage (Figure 3C). Yet this apparent transferability reflects a structural quirk: 86.7% of compatible protein pairs offer only a single candidate pair. Once multiple candidates exist, maximum cohort-to-cohort loss grows, reaching 5.58 percentage points among protein pairs with three or more candidates (Table S11).

We next asked a central clinical question: when an immune-mediated disease associates with different HLA alleles across ancestries, do those risk alleles share conserved herpesvirus–tissue targets? Using rank-equalized pairs in disease-relevant organs (skin, colon, pancreas, or skeletal muscle), we evaluated seven published trans-ethnic clinical risk sets. We also included a multi-locus comparator pairing the European 8.1 ancestral haplotype (a conserved autoimmune HLA block linked to myositis) with systemic alleles showing genetic epistasis with *ERAP1* (Table 1). We focused on protein pairs reaching at least two listed risk alleles (eligible pairs) and tested how often all risk alleles reachable by a protein pair could be covered (bridged) at three levels (Figure 3D). Level 1 (single-pair bridging) required one exact viral–self nine-mer pair to cover every reachable risk allele, Level 2 allowed one shared P4–P7 core with alternative P2/P9 anchors, and Level 3 (a three-pair relay) allowed up to three non-overlapping pairs (≥ 9 residues apart in both proteins). We also tracked how often Level 3 covered every named allele in the clinical set, not only the subset reachable by that protein pair. Strikingly, clinical HLA risk sets split cleanly into **two contrasting bridging regimes** (Figure 3D and Table 1).

In **Regime I (shared-pocket risk families)**, trans-ethnic risk alleles share convergent groove chemistry and are predicted to co-present the exact same herpesvirus–self nine-mer pair. This pattern is compatible with the heterologous viral memory hypothesis of autoimmunity and drug-induced SCARs, where drug binding inside HLA pockets can trigger pre-existing herpesvirus memory T cells [3]. Measured by Jaccard overlap (the fraction of shared viral–self targets out of two alleles’ combined targets) relative to non-risk allele pairs matched on the same HLA locus pairs, co-presentation enrichment reached 11.51× across European and Asian *HLA-B*27* subtypes in ankylosing spondylitis [13, 26]. Enrichment reached 11.95× across B58-supertype SCAR alleles in allopurinol and abacavir hypersensitivity [15, 18]. For every eligible protein pair in both two-allele families, one nine-mer pair bridged both named alleles (Table 1). Larger clusters showed the same Level 1 dominance across reachable alleles, though individual protein pairs rarely engaged all four or five named alleles simultaneously. Level 1 bridged 98.0% of eligible pairs in the mixed five-allele co-trimoxazole SCAR set (combining the B44/B38 cluster [17] with Southeast Asian *B*15:02* ; 3.16× enrichment). Likewise, Level 1 bridged 99.2% in the four-allele nevirapine HLA-C F-pocket (C-terminal P9 anchor pocket) cluster (2.00× enrichment, proxying *C*18:01* with groove-identical *C*18:02* [16]). At Level 3, nearly every eligible protein pair in both sets bridged its full reachable allele subset (Table 1). Psoriasis sat as a boundary case, pairing *HLA-C*06:02* /*C*12:03* [40] with *HLA-B*57:01* representing the broader two-digit (allele-family) *HLA-B*57* signal [38]. It showed 0.98× enrichment and 95.6% Level 1 bridging (Figure 3D and Table 1).

In **Regime II (divergent cross-locus risk families)**, disease susceptibility spans structurally incompatible HLA supertypes across ancestries or loci. We evaluated carbamazepine SCAR (East Asian *HLA-B*15:02* versus European and East Asian *HLA-A*31:01* [14, 39]) and representative four-digit (protein-level) subtypes of two-digit class I islet modifiers in type 1 diabetes [37]. We also evaluated our multi-locus myositis/ERAP comparator combining the 8.1 ancestral haplotype [41] with *ERAP1*-epistatic alleles in Behçet’s disease [27] and birdshot uveitis [29] (evaluated alleles in Table 1). Across these divergent sets, Jaccard co-presentation enrichment fell below non-risk allele pairs matched on the same HLA locus pairs (0.00- to 0.74-fold), and far fewer protein pairs reached two incompatible alleles (Table 1). Swapping P2/P9 anchors around one conserved core (Level 2) added at most 0.2 percentage points in any of the three sets. Single-pair bridging stood at 0.0% in carbamazepine SCAR, 50.0% in type 1 diabetes, and 72.3% in myositis/ERAP. Stepping up to three non-overlapping pairs from the same viral and human proteins (Level 3) restored bridging of each pair’s reachable alleles across all three sets (Figure 3D). Level 3 bridged 85.7% (6*/*7, both named alleles) in carbamazepine SCAR and 91.7% (11*/*12 reachable versus 0*/*12 all three named) in type 1 diabetes. It reached 99.0% (478*/*483 reachable versus 1*/*483 all four named) in myositis/ERAP (Table 1). Across all eight clinical sets, these compact three-pair relays retained 91.9%–99.9% of risk-allele carriers covered by the full protein pair in 1000 Genomes (Table 1).

### Spaced peptides within one protein span distinct HLA supertypes and mostly separate ERAP trimming across ancestries

To understand why three non-overlapping peptides inside the same viral and human proteins suffice to span divergent HLA supertypes and survive polymorphic antigen processing, we tested three factors. We asked how spacing sibling peptides apart reduces redundant binding to the same HLA alleles, how *ERAP1* /*ERAP2* and HLA alleles vary across continents, and whether spaced peptides share trimming fates in *ERAP1* /*ERAP2*-perturbed cells (Figure 4A–D). Overlapping nine-mer windows inside a protein often share sequence segments and predicted HLA alleles. Sibling pairs therefore cover fewer total HLA alleles together than size-matched sets from unrelated proteins controlled for per-pair HLA breadth (an observed-to-null union-breadth ratio below 1.0; Figure S1 and Table S6). In our skin–alphaherpesvirus test set, this ratio began at 0.878 under rank-equalized NetMHCpan, with concordant uncalibrated ratios across both predictors and the full six-organ screen (Figure 4A and Table S6). Separating sibling nine-mers into non-overlapping windows (≥ 9 residues apart in both proteins) removed 85.3%–91.9% of that redundancy. That separation lifted the ratio to 0.982 under rank equalization (and 0.993–0.995 uncalibrated). Spacing peptides further (≥ 30 residues and ≥ 6 substitutions) pushed the ratio near unity (0.993 rank-equalized, remaining deficit two-sided *p* = 0.012; both uncalibrated ratios near unity, Table S6). Without binding predictors, the same spacing yielded 0.981 across empirical MS ligands from 8,446 human proteins in the Nilsson monoallelic MS archive, where each cell line expresses one HLA allele (Figure 4A) [53]. Across multi-candidate protein pairs in the broader uncalibrated NetMHCpan screen, two-way clustered regressions linked stronger hydropathy variation [69] to higher union breadth and more added HLA supertypes (both *p* ≤ 0.0014). Conversely, low-complexity regions narrowed breadth (*p <* 10^−30^). In MHCflurry, the supertype association replicated (*p* = 0.0012), whereas conditional union breadth was small and non-significant (*p* = 0.331; STAR Methods and Table S6). Spacing sibling nine-mers apart within compositionally varied proteins thus removes most redundant HLA binding, allowing a few peptides from one protein pair to behave nearly like independent proteins across HLA supertypes.

**Figure 4.**
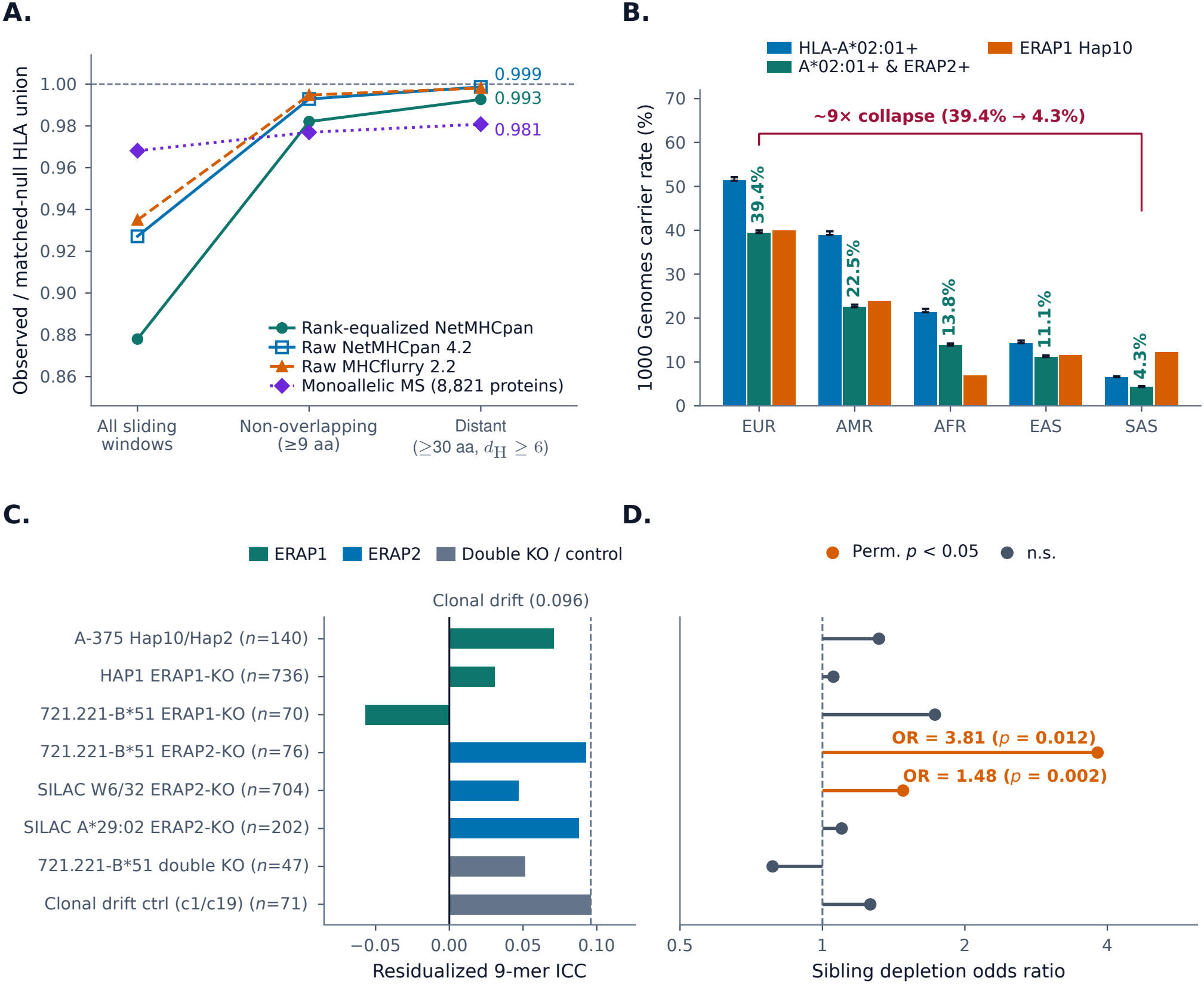
Non-overlapping intra-protein windows decouple HLA supertypes and continuous ERAP fold-changes while revealing context-specific binary ERAP2 co-depletion. **A.** Sequence-independence ladder tracking observed-to-matched-null HLA union breadth from all sliding windows to non-overlapping (≥ 9 aa) and distant divergent windows (≥ 30 aa, *d*_H_ ≥ 6) across rank-equalized NetMHCpan, raw NetMHCpan 4.2, raw MHCflurry 2.2, and empirical MS ligands from up to 8,821 human proteins in the predictor-free Nilsson monoallelic MS archive. **B.** Continental carrier frequencies across 2, 504 1000 Genomes Phase 3 donors for *HLA-A*02:01* ^+^, joint *HLA-A*02:01* ^+^ and functional *ERAP2* ^+^ carriage (brackets show certain-to-possible bounds; nearly nine-fold EUR-to-SAS collapse), and hypoactive *ERAP1 Hap10* carriage (0*/*744 within-population ERAP–HLA pairs at *q <* 0.05). **C.** Residualized intraclass correlation (ICC) of log_2_(perturbed*/*wild-type) MS fold-changes across strictly non-overlapping sibling nine-mers for all eight isogenic contrasts (protein counts *n* per system) versus identical-genotype clonal drift (dashed line, ICC = +0.096). **D.** Aligned log-scale binary sibling-depletion odds ratios (wild-type-only detection or ≥ 2-fold drop) across the same eight contrasts; orange lollipops mark the two contrasts with stratified permutation *p <* 0.05 (SILAC W6/32 *ERAP2* -KO, OR = 1.48, *p* = 0.002; 721.221-B*51:01 *ERAP2* -KO, OR = 3.81, *p* = 0.012).

Upstream of HLA groove loading, we next tested whether local HLA alleles co-segregate with *ERAP1* /*ERAP2* variants or whether parallel continental frequency gradients compound donor loss. Polymorphic *ERAP1* allotypes span hypoactive (*Hap10*) to hyperactive (*Hap2*) trimming activity. Meanwhile, a common *ERAP2* splice variant (rs2248374) triggers nonsense-mediated mRNA decay and complete ERAP2 loss in homozygotes. We extracted 13 functional *ERAP1* /*ERAP2* coding and splice variants across two overlapping 1000 Genomes cohorts (Phase 3 and high-coverage NYGC; STAR Methods and Table S10). After adjusting for population membership, no chromosome 5q15 *ERAP1* /*ERAP2* association with chromosome 6p21 *HLA-A/B/C* survived false discovery rate correction in either cohort. No pair passed *q <* 0.05, and maximum partial *R*^2^ was 4.5 × 10^−3^ (Table S10). Across continents, however, parallel frequency gradients compounded sharply (Figure 4B). Functional *ERAP2* carriage was about 73% in Europeans and 72% in South Asians, whereas *ERAP2* -null homozygosity rose from 26.8% in Europeans to 37.7% in Africans. At the same time, hypoactive *ERAP1 Hap10* rose from 7.0% in Africans to 40.0% in Europeans, while standalone *HLA-A*02:01* carriage dropped to 6.7% in South Asians (population ranges in Table S10). Whenever an *HLA-A*02:01* -restricted epitope also depends on functional ERAP2 trimming, requiring both traits produces a nearly nine-fold continental decline in joint genotype carriage. We estimated conservative certain-to-possible HLA bounds to account for slash-ambiguous calls (STAR Methods). Under these bounds, joint carriage of *HLA-A*02:01* and functional *ERAP2* (rs2248374 A) fell from 39.36%–39.96% in Europeans to 4.29%–4.50% in South Asians. Admixed American, African, and East Asian cohorts lay at intermediate levels (Figure 4B and Table S10). Even without local genetic linkage between chromosomes 5q15 and 6p21, parallel continental frequency gradients therefore compound donor loss whenever a single epitope depends on both *HLA-A*02:01* and functional ERAP2.

To test whether losing ERAP1 or ERAP2 depletes spaced sibling peptides from the same protein together or leaves non-overlapping peptides independent, we reanalyzed 29, 365 human class I 8–14-mer MS ligands (16, 088 nine-mers) with resolved flanking (P−1) and P1 residues across four isogenic *ERAP1* /*ERAP2* knockout or variant cell-line cohorts [28–31]. These comprised A-375 melanoma (*Hap10* versus *Hap2*), HAP1 *ERAP1* -knockout, 721.221-*HLA-B*51:01 ERAP1* /*ERAP2* -knockout, and SILAC lymphoblastoid *ERAP2* -knockout assays. Together they spanned six active single-enzyme perturbations, one double knockout, and one identical-genotype clonal drift control (Figure 4C,D and Table S10). For peptides quantified in both conditions, we adjusted log_2_(perturbed*/*wild-type) fold-changes for presenting allele, peptide length, and baseline intensity. We then estimated one-way intraclass correlation (ICC) across spaced sibling nine-mers from the same protein. Across all six active contrasts, sibling fold-change correlation remained small (ICC = −0.057 to +0.093). Even the largest value stayed numerically close to drift between identical-genotype double-knockout clones (ICC = +0.096; Figure 4C). Because weak continuous correlation does not rule out shared peptide loss, we also tested binary sibling co-depletion on wild-type-presented, non-overlapping nine-mers (defining loss as wild-type-only detection or a ≥ 2-fold drop). Under allele- and length-stratified permutation tests, two *ERAP2* -knockout assays showed significant binary co-depletion. These were SILAC pan-HLA *ERAP2* knockout (OR = 1.48, *p* = 0.002) and 721.221-*HLA-B*51:01 ERAP2* knockout (OR = 3.81, *p* = 0.012). None of the remaining six contrasts showed significant excess (*p* ≥ 0.234; Figure 4D). Non-overlapping sibling peptides thus show weak continuous trimming correlation across tested contexts while retaining measurable binary co-depletion in specific *ERAP2* -knockout assays.

### Compact three- to four-peptide relays achieve near-exact global diploid coverage across populations and ERAP strata

To determine the smallest multi-peptide panel that covers global human genotypes across all 26 populations without building separate regional reagents, we used a simple stepwise greedy rule: iteratively add whichever viral–self pair covers the most remaining uncovered people. Because each added pair brings diminishing returns, this stepwise rule is guaranteed to capture at least 63% of the theoretical optimum for any fixed panel size (STAR Methods). In practice, it performed far better: compared against the exact mathematical minimum needed to cover every reachable donor (STAR Methods), stepwise greedy selection matched the exact minimum in 100.0% of 1, 793 rank-equalized skin–alphaherpesvirus protein pairs with multiple candidates. Across uncalibrated pairs it matched 99.9%, never exceeding the optimum by more than one pair (Figure 5A). Among broadly compatible rank-equalized protein pairs reaching at least half of global donors (*n* = 252), 68.3% required at least two pairs to cover 95% of reachable donors. Across all 252 broadly compatible protein pairs, a mean of 2.73 pairs (at most 12) recovered every reachable global donor (Figure 5A).

**Figure 5.**
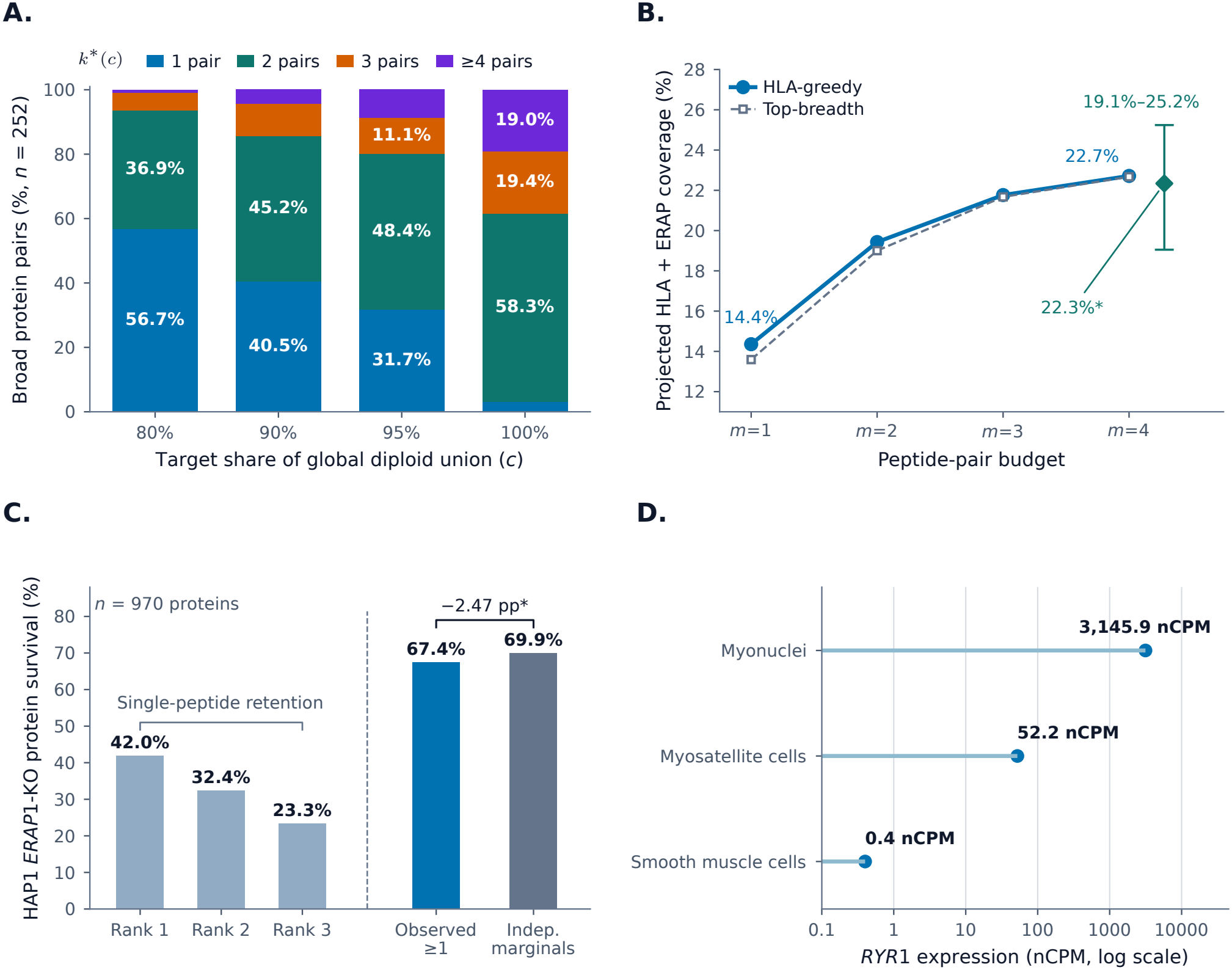
Exact minimum-size global diploid relays, joint HLA+ERAP survival trajectories, HAP1 three-peptide buffering, and single-cell *RYR1* heterogeneity. A. Distribution of exact mixed-integer linear programming (MILP) minimum panel sizes *k^∗^*(*c*) required to capture *c* ∈ {80%, 90%, 95%, 100%} of reachable global diploid donors across *n* = 252 broadly compatible rank-equalized skin–alphaherpesvirus protein pairs (100.0% exact match between greedy selection and MILP optimum; 68.3% require ≥ 2 pairs at 95%; mean *k^∗^* = 2.73, max 12 at 100%). **B.** Joint HLA+ERAP projected coverage across budgets *m* = 1–4 for 2, 871 skin–alphaherpesvirus protein pairs (*k* ≥ 3) in 2, 504 typed 1000 Genomes donors (HLA-greedy rising from 14.36% to 22.71% independent; top-breadth comparator in gray), paired at *m* = 4 with reused-peptide event deduplication (22.34%*^∗^*, diamond) and fixed-marginal dependence bounds (19.05%–25.24%, teal bracket). **C.** Single-peptide retention across wild-type abundance Ranks 1–3 (42.0%, 32.4%, 23.3%) beside empirical three-peptide survival (≥ 1 retained sibling, 67.42%) versus expectation under independent rank survival (69.89%; difference −2.47 pp*^∗^*, 95% CI [-4.13, -0.76]) across 970 HAP1 *ERAP1* -knockout proteins. **D.** Directly measured Human Protein Atlas single-cell *RYR1* (ENSG00000196218) transcript abundance across skeletal-muscle cell types (3,145.9, 52.2, and 0.4 nCPM; ∼ 7, 865× lineage span; transcript values do not assign the source cell of an eluted peptide).

We next asked whether this multi-peptide requirement depends on the target human organ or on viral genome architecture. We measured each protein pair’s single-pair deficit—the reachable coverage missed by its widest single peptide pair. We evaluated deficits across all 12 viruses and seven uncalibrated human gene cohorts (six high-expression organs plus a low-expression comparator). Mean deficits stayed virtually invariant across host organs (Table S1). Instead, deficits scaled with viral open-reading-frame (ORF) length, consistent with longer polyproteins offering more candidate windows across HLA pockets. Deficits rose from 3.1%–3.7% in compact HPV-16 and influenza A proteins through intermediate levels in multi-ORF herpesviruses to 9.1%–14.1% in long enteroviral and coronaviral polyproteins (Table S1). Across these cohorts, diploid donor deficits stayed consistently smaller than unweighted deficits weighting all 126 alleles equally (Table S1). That buffering reflects up to six inherited alleles per donor alongside allele frequencies and co-carriage.

We next tested how compact multi-peptide panels hold up when HLA presentation and ERAP trimming act together across human genotypes and knockout cells (Figure 5B,C and Table S10). To retain sufficient multi-candidate protein pairs, we evaluated 2, 871 skin–alphaherpesvirus pairs with three or more candidates under the uncalibrated cutoff, selecting up to four pairs per protein pair. We applied cell-line MS-calibrated per-peptide non-depletion probabilities across 2, 504 typed 1000 Genomes donors (STAR Methods). Under independent-pair survival, projected coverage rose from 14.36% at one pair to 22.71% at up to four HLA-greedy pairs, closely matching equal-sized panels ranked by allele breadth (Figure 5B). Counting reused constituent peptides once (present in 30.7% of panels) adjusted coverage slightly to 22.34%. Varying cross-pair dependence at fixed marginal survival bounded projected coverage between 19.05% and 25.24% (dependence bounds rather than a confidence interval; Figure 5B and Table S10). To test multi-peptide buffering directly in living cells, we examined 970 proteins with at least three wild-type siblings in HAP1 *ERAP1* -knockout cells (Figure 5C). Individually, the top three wild-type-abundance siblings each survived in fewer than half of proteins (23.3%–42.0%). At least one of those three wild-type siblings was retained in 67.42% of proteins versus 69.89% expected under independent rank survival. That −2.47-percentage-point shortfall (protein-bootstrap 95% CI [-4.13, -0.76]; Figure 5C) confirms preserved three-peptide retention with a modest measured shortfall from sibling dependence.

While multi-peptide panels buffer allelic HLA and ERAP variation across individuals, bulk organ expression catalogs can still mask cell-type heterogeneity inside a target tissue. Examining Human Protein Atlas single-cell profiles [70], ryanodine receptor-1 (*RYR1*, ENSG00000196218) spanned nearly four orders of magnitude (∼ 7, 865-fold) across skeletal-muscle lineages. Expression fell from 3,145.9 normalized counts per million (nCPM) in myonuclei to 52.2 nCPM in myosatellite cells and 0.4 nCPM in smooth muscle cells (Figure 5D). These transcript measurements illustrate steep within-organ lineage heterogeneity in skeletal muscle rather than assigning the cellular source of any eluted peptide.

### Blinded fixed-size panel selection expands multi-HLA human-cell presentation while exposing assay and sequence boundaries

Because the global relay estimates above relied on predicted HLA binding, we next tested out of sample whether selecting one to four complementary peptides per protein from sequence predictions alone expands experimentally measured HLA surface presentation on real human cells. Using external single-protein datasets independent of viral–self pairing, we compared four blinded sequence-only rules (Figure 6A–D and Table S7). These were peak-score ranking (best single-allele rank), *HLA-A*02:01* -priority (best predicted *HLA-A*02:01* rank), unweighted allele-greedy (maximizing unique predicted alleles), and diploid donor-greedy (submodular) optimization. We evaluated all four rules across three contrasting experimental regimes: broad 50-HLA human-cell surface display (ESCAPE-seq), sparse autopsy tissue shotgun MS, and historically *HLA-A*02:01* -skewed IEDB viral T-cell epitope pools.

**Figure 6.**
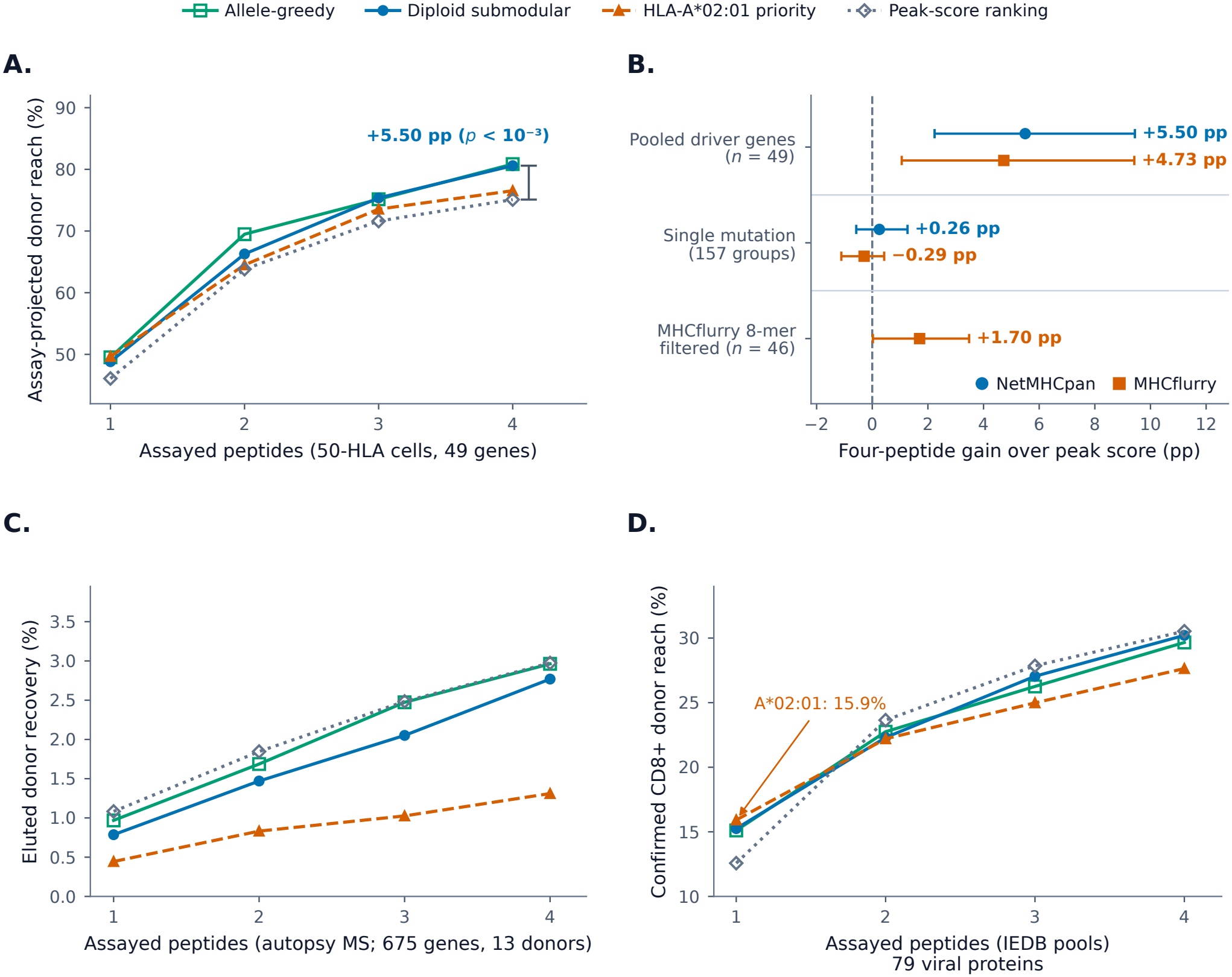
Blinded equal-budget peptide selection across 50-HLA human-cell presentation, single-mutation boundaries, autopsy shotgun MS, and viral T-cell pools. **A.** Blinded equal-budget selection (*m* = 1–4 nine-mers per gene pool; shared top strategy legend) on the 50-HLA ESCAPE-seq library (49 driver genes), measuring 1000 Genomes diploid donor coverage projected from confirmed surface presentation (+5.50 pp, *p <* 10*^−^*^3^ at *m* = 4; African donors 69.7% → 75.3%). **B.** Four-peptide diploid submodular gain over peak-score ranking (percentage points, paired gene-bootstrap 95% CIs) contrasting pooled driver genes (*n* = 49; +5.50 NetMHCpan, +4.73 MHCflurry), single point-mutation groups (157 groups; +0.256, -0.293), and MHCflurry eight-mer training-filtered genes (*n* = 46; +1.70; Table S7). **C.** Equal-budget eluted donor recovery across 13 HLA-typed donors for 675 NetMHCpan EL-filtered human genes in unfractionated autopsy tissue shotgun MS (∼ 1%–3% detection floor; 2.97% peak vs. 2.77% diploid at *m* = 4). **D.** Equal-budget confirmed CD8^+^ T-cell donor reach across 79 viral proteins in archival IEDB pools (*HLA-A*02:01* -priority leads at *m* = 1 [15.9%]; all strategies converge to 27.6%–30.5% at *m* = 4).

We first tested ESCAPE-seq [65]—the largest available 50-HLA human-cell surface-display benchmark—which sequences barcoded peptide libraries displayed across 50 single-HLA human reporter cell lines in parallel. It assays sliding nine-mer windows across point mutations in 49 oncogenic driver genes and separately across 48 wild-type human proteins. We scored each blinded panel by the projected share of 2,693 1000 Genomes donors carrying at least one HLA allotype confirmed positive by ESCAPE-seq for at least one selected nine-mer. Pooling all assayed mutation windows per driver gene, NetMHCpan 4.2 diploid submodular selection had higher projected coverage than peak-score ranking at three peptides. At four peptides, diploid selection reached 80.59% versus 75.10% for peak-score ranking (+5.50 percentage points, paired gene-bootstrap 95% CI [2.24, 9.44], *p <* 10^−3^; Figure 6A). Across comparators at four peptides, *HLA-A*02:01* -priority reached 76.5% while unweighted allele-greedy performed comparably (80.9%). In African donors, diploid selection lifted coverage over peak-score ranking from 69.7% to 75.3%. The four-peptide pooled gain was also observed with MHCflurry 2.2 (79.8% versus 75.1%, +4.73 points, *p* = 0.005). Removing 250 of 1, 491 nine-mers sharing an eight-mer with MHCflurry affinity and processing training files narrowed that gain to +1.70 points across 46 genes (95% CI [+0.02, +3.48]). Also excluding peptides overlapping its presentation-fit table left that gain unchanged (Figure 6B and Table S7).

A striking mechanistic contrast emerged when we disaggregated each driver gene into single point-mutation groups (Figure 6B). In 35 of the 49 (71.4%) pooled panels, the four selected peptides spanned distinct mutation sites and did not co-occur in any single recorded mutation variant. Restricting selection strictly within each of 157 individual gene–mutation groups (each representing one point mutation, weighting each gene equally) narrowed the four-peptide gain. In NetMHCpan, the gain fell to +0.256 points (74.46% peak versus 74.72% diploid, paired gene-bootstrap 95% CI [-0.575, +1.268]), and in MHCflurry to -0.293 points. Across the 48 wild-type proteins, NetMHCpan diploid selection showed a smaller, non-significant difference over peak-score ranking (74.9% diploid versus 73.3% peak-score at four peptides, *p* = 0.072; Table S7). Mirroring our spacing ladder (Figure 4A), multi-peptide donor gains emerge when candidate catalogs span sequence-diverse regions (such as multi-mutation pools or whole viral and host proteins), whereas overlapping single-mutation windows limit four-peptide diversification.

To test whether these multi-peptide gains persist when experimental coverage is sparse or historically allele-skewed, we next evaluated two archival datasets (Figure 6C,D and Table S7). We first tested unfractionated autopsy tissue shotgun MS from the HLA Ligand Atlas across 675 human genes and 13 HLA-typed donors using NetMHCpan EL-filtered nine-mers, where baseline per-peptide detection sits at 1%–3%. Scoring recovery as the share of donors with at least one selected nine-mer eluted, peak-score ranking slightly exceeded diploid selection at four peptides (2.97% versus 2.77%). An alternate pool without the EL-training exclusion showed the same pattern (Table S7), consistent with sparse shotgun MS favoring abundant single ligands. Second, we evaluated archival IEDB viral CD8^+^ T-cell pools across 79 viral proteins, matching blinded picks against confirmed epitope HLA restrictions and projecting onto 1000 Genomes donors. Historical focus on *HLA-A*02:01* favored *HLA-A*02:01* -priority at a single peptide (15.9% versus 15.2% diploid and 12.6% peak-score). By four peptides, all four rules converged within 27.6%–30.5%, with diploid submodular at 30.2% and peak-score at 30.5% (Figure 6D). Diploid donor-greedy selection thus improved projected coverage over peak-score ranking in pooled multi-HLA mutation catalogs, whereas the advantage did not persist within single overlapping mutations or sparse, allele-skewed archival assays.

## Discussion

Human HLA class I genes are the most polymorphic loci in the genome, shaped by pathogen-driven balancing selection across geographic regions. Bridging these divergent continental HLA and ERAP repertoires to shared peripheral target organs—across both healthy tissue ligands and contrasting experimental regimes—rests on three reinforcing biological features of persistent human herpesviruses. First, atomic separation between groove anchors (P2/P9) and solvent-exposed central positions (P4–P8) lets sequence-divergent viral and self nine-mers display matching central motifs across polymorphic grooves [9, 13, 34, 36]. Detecting this pattern cleanly across loci requires per-allotype rank equalization to remove raw HLA-C binder inflation [51]. Second, unlike rapidly mutating enteroviruses, HIV-1, or hepatitis C virus [68, 71], DNA herpesviruses preserve near-invariant central residues (99.3% equal-species P4–P8 identity) during lifelong latency and reactivation. Prior human studies show that repeated subclinical reactivation of HCMV, EBV, and HSV-1/2 drives memory expansion and seeds skin, mucosal epithelia, skeletal muscle vasculature, and central nervous system borders with tissue-resident CD8^+^ memory T cells [1–3]. Third, conserved viral P4–P7 motifs overlap 10.6%–14.0% (357 to 1,841 distinct ligands per organ) of HLA class I self-ligands physically eluted across all six benign human organs. In the predicted six-organ binder catalog, five or more herpesviruses also converge on 8,229 human central motifs (1.16× independent-lineage expectation, *z* = +20.0).

This architecture unifies two sharply contrasting clinical patterns across HLA-associated diseases [2, 3]. In Regime I syndromes, regional risk alleles share convergent pocket chemistry and show 2.00- to 11.95-fold higher target overlap for co-presenting identical herpesvirus–self nine-mer pairs relative to locus-matched non-risk alleles. Both two-allele shared-pocket pairs—ankylosing spondylitis *HLA-B*27:05* /*B*27:04* [13, 26] and B58-supertype hypersensitivity to allopurinol and abacavir (*HLA-B*58:01* /*B*57:01*) [15, 18]—bridge every eligible protein pair with a single peptide pair. Larger shared-pocket sets in co-trimoxazole [17] and nevirapine hypersensitivity [16] show the same single-pair dominance across reachable alleles. Under the heterologous viral memory model of drug-induced SCARs [3], lifelong herpesvirus epitopes pre-seed susceptible tissues with poised CD8^+^ memory clones. Non-covalent drug binding inside specific HLA pockets can then alter the presented peptide repertoire or stabilize TCR engagement, leaving those clones poised to cross-react [72]. Psoriasis occupies the mechanistic boundary, blending shared *HLA-C*06:02* /*C*12:03* pockets [40] with the cross-locus *HLA-B*57* signal [38].

By contrast, Regime II syndromes associate with structurally incompatible HLA supertypes across ancestries or loci. Examples include carbamazepine SCAR (East Asian *HLA-B*15:02* vs. European and East Asian *HLA-A*31:01*) [14, 39], islet class I modifiers in type 1 diabetes [37], and multi-locus myositis and *ERAP1* -epistatic inflammatory haplotypes [27, 29, 41]. Here single-peptide overlap collapses, and far fewer protein pairs engage two incompatible alleles at once. Yet expanding to three non-overlapping peptide pairs inside the same conserved proteins bridges most eligible pairs across their reachable alleles (including 6*/*7 across both named carbamazepine alleles). Even so, single protein pairs rarely span three or four incompatible alleles simultaneously. Biologically, this protein-level handoff parallels multi-epitope EBV cross-reactivity in multiple sclerosis [6–8] and the 106 herpesvirus-linked autoantigens replicated across two biobank cohorts [21]: shared protein substrates can engage distinct ancestral HLA alleles through spatially separated epitopes.

Our joint chromosome 5q15 and 6p21 analyses underscore why translational immunology must move past single-epitope *HLA-A*02:01* shortcuts [42]. Locally, no population-adjusted *ERAP1* /*ERAP2* –HLA association survived false-discovery-rate correction (Table S10). Across continents, however, parallel frequency gradients compound sharply whenever an epitope requires both loci. Joint carriage of *HLA-A*02:01* and functional *ERAP2* shrinks nearly nine-fold from Europeans (39.36%–39.96%) to South Asians (4.29%–4.50%). Spaced candidate nine-mers across sequence-diverse protein domains approach matched-null HLA supertype breadth and show weak continuous fold-change correlations across four isogenic ERAP cohorts [28–31]. Context-specific binary sibling co-depletion still persists in two *ERAP2* -knockout assays, while empirical three-peptide buffering in HAP1 *ERAP1* -knockout cells preserved 67.42% retention with a modest −2.47-percentage-point shortfall relative to independent survival across the top three wild-type peptides. These findings reinforce recent evidence that HLA anchor architecture gates ERAP trimming effects [33] and that processing perturbations shift repertoires consistently across genotypes [73]. Compact three- to four-peptide panels per sequence-diverse antigen therefore offer a practical template without separate regional reagent sets. They can guide globally inclusive viral–self tetramer assays, tolerizing immunotherapies, T-cell diagnostics, and multi-HLA off-target safety screens for engineered TCR therapies.

### Limitations of the study

HLA presentation compatibility, central-position conservation, and peripheral organ elution define the physical peptide substrate available to circulating T cells. Functional activation, clonal expansion, and tissue injury additionally depend on host TCR repertoire composition, local cytokines, compartmentalized B-cell and intrathecal antigen presentation [74], and reactivation kinetics [2, 35, 36]. On verified natural human–pathogen TCR pairs (*n* = 127), contact-weighted CrossDome reaches 0.761 AUROC, yet separation at the stringent 0.1% score cutoff narrows once *HLA-A*02:01* -skewed backgrounds are reweighted (3 vs. 0 hits). Position-by-position nine-mer alignment also misses offset binding registers [13], peptide conformational plasticity [9, 48], and TCR CDR3 loop remodeling [36]. Moreover, canonical P2/P9 anchors do not apply to every allele: *HLA-B*08:01* (in the 8.1 myositis set and PDB 1MI5) anchors primarily at P3 and P5. Fine groove variants such as *HLA-B*44:02* versus *B*44:03* (differing at groove residue 156) can also alter peptide conformation despite overlapping repertoires, motivating downstream 3D structural TCR–pHLA modeling [75].

Dataset boundaries also frame interpretation. In the six-organ HLA Ligand Atlas [54], pan-HLA class I shotgun MS measures only human self-ligand elution with finite donor and sensitivity depth across 51 runs, whereas viral presentation and shared HLA compatibility are predicted. Neither bulk organ MS nor single-cell transcriptomes (Figure 5D) identify the exact cell type presenting an eluted peptide. Equalizing the top-ranked peptide fraction per allele likewise calibrates relative motif selectivity rather than absolute cell-surface HLA-C versus HLA-A/B abundance. In training-set overlap audits, filtering against documented NetMHCpan EL records retains 3,419 peripheral ligands. However, residual overlaps persist in MHCflurry binding-affinity and antigen-processing training sets (559 exact and 812 eight-mer overlaps; 561 and 844 when including its combined presentation training set; Table S4). Similarly, four-peptide ESCAPE-seq gains emerge across multi-mutation gene pools rather than single overlapping mutation windows [65], and narrow after MHCflurry eight-mer training exclusion (+1.70 points across 46 genes). Finally, our *ERAP1* /*ERAP2* projections extrapolate cell-line non-depletion probabilities onto unmodified nine-mers across worst- to best-case cross-pair dependence bounds (19.05%–25.24%) without modeling post-translational modifications or spliced peptides. Direct *ex vivo* tetramer sorting on unmanipulated human T cells, single-cell TCR sequencing, and primary tissue co-culture across diverse global HLA haplotypes represent the critical next experimental step.

## Resource availability

### Lead contact

Further information and requests for resources should be directed to and will be fulfilled by the lead contact, Amir Asiaee.

## Materials availability

This study did not generate new wet-laboratory reagents or biological specimens.

## Data and code availability

- All proteomic, structural, transcriptomic, population-genetic, T-cell receptor, and immunopeptidomic datasets analyzed in this study are publicly available from the repositories and accession numbers listed in the Key Resources Table.
- Reproducible Python source code, automated unit tests, derived summary tables, figure-generation scripts, and sequential exploratory R Markdown walkthrough reports are available at https://github.com/AsiaeeLab/herpesvirus-hla-mimicry; academic NetMHCpan 4.2 binaries remain governed by DTU Health Tech licensing terms.
- Any additional information required to reanalyze the data reported in this paper is available from the lead contact upon request.

## Acknowledgments

Elements of this paper were supported by National Institutes of Health grants P50GM115305, R01HG010863, R01AI152183, R21AI139021, U01AI154659, and U54AI205728, and by institutional funds from the Department of Biostatistics and Department of Biomedical Informatics at Vanderbilt University Medical Center and the Institute for Immunology and Infectious Diseases, Murdoch University. E.J.P. receives current primary funding from R21AI139021, U54AI205728, and the LEO Foundation. S.A.M. is supported by National Institutes of Health grants 1R21AI203182-01, 2P30AI110527 (Tennessee Center for AIDS Research), 1P01HL174442-01A1, 1U54AG089326 (Vanderbilt-coordinated human Virome Collaborative Center, V2C2), 1U24OD035523 (ECHO Laboratory Core at Vanderbilt), and 2R01AI077505. We thank Nebojša Jojić for helpful collaborative discussions on Keystone viral–self cross-presentation.

## Author contributions

A.A., E.J.P., and S.A.M. conceptualized the Keystone viral–self cross-presentation framework and trans-ethnic clinical immunogenetic hypotheses. A.A. designed the mathematical, statistical, and submodular optimization methodology, implemented the computational pipeline, analyzed the structural, viral, population-genetic, and peripheral immunopeptidomic datasets, generated the figures, and wrote the manuscript with critical immunological and clinical input and revisions from E.J.P. and S.A.M.

## Declaration of generative AI and AI-assisted technologies in the writing process

During the preparation of this work, the authors used Gemini (Google) and Codex (OpenAI) in order to assist with code debugging, data visualization, and manuscript editing. After using these tools, the authors reviewed and edited the content as needed and take full responsibility for the content of the publication.

## STAR Methods

### Key resources table

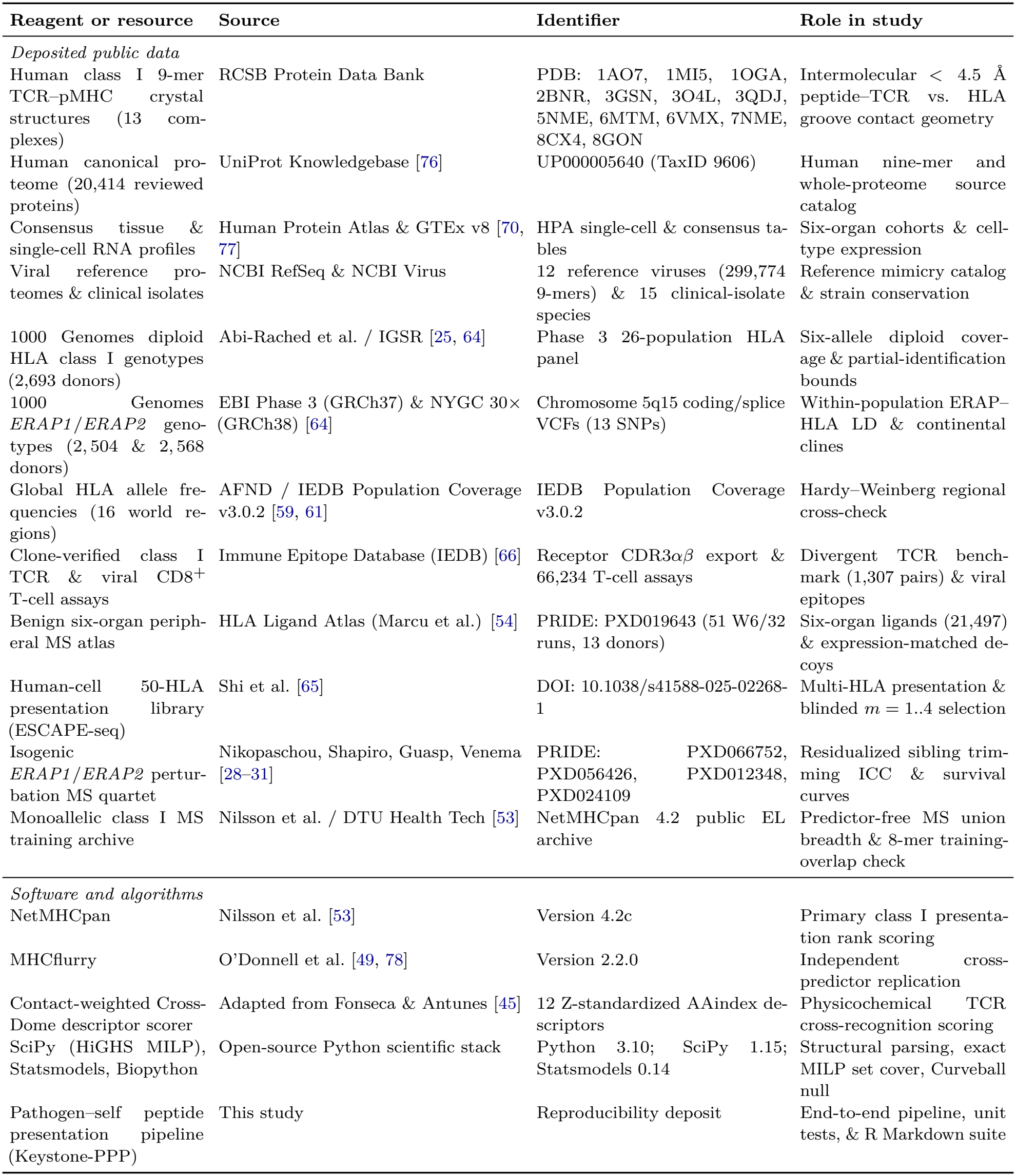

### Experimental model and study participant details

This computational study analyzed de-identified, publicly deposited human immunogenetic, structural, immunopeptidomic, T-cell receptor, and viral sequence datasets under the ethical approvals of the originating studies. Diploid *HLA-A*, *HLA-B*, and *HLA-C* coverage analyses encompassed 2,693 individuals across 26 populations in five continental superpopulations—African (AFR, *n* = 712), Admixed American (AMR, *n* = 373), East Asian (EAS, *n* = 536), European (EUR, *n* = 529), and South Asian (SAS, *n* = 543)—from the complete Abi-Rached et al. 1000 Genomes HLA panel [25, 64]. This panel expands the 1,267-donor cohort of Gourraud et al. [24] and retains 189 related or additional International Genome Sample Resource (IGSR) individuals for consistency with published population HLA frequencies. These HLA genotypes were cross-linked to 2, 504 unrelated Phase 3 genomes and 2, 568 NYGC high-coverage genomes typed across 13 functional *ERAP1* /*ERAP2* variants, alongside regional allele frequencies across 16 geographic regions from AFND [59, 61]; donor sex and age were not modeled as covariates. Primary tissue immunopeptidomics analyzed 51 pan-class-I W6/32 MS runs from PRIDE PXD019643 spanning six benign peripheral organs (brain, colon, lung, skeletal muscle, pancreas, and skin) across 13 distinct donors (35 HLA-typed peripheral tissue specimens from 11 distinct donors with matched HPA expression and NetMHCpan EL-filtered ligands in transcript-decoy tests) [54]. Cell-line presentation benchmarks analyzed 141 monoallelic datasets in the Nilsson archive [53], the 50-HLA human-cell ESCAPE-seq library [65], and four isogenic human cell-line *ERAP1* /*ERAP2* perturbation cohorts [28–31].

### Method details

#### Three-dimensional TCR–pMHC contact parsing and clone-verified TCR benchmarking

Crystallographic coordinates for solved human MHC class I ternary complexes bound to unmodified nine-mer peptides and non-engineered *αβ* TCRs were retrieved in mmCIF format from the RCSB Protein Data Bank and deduplicated to one structure per unique nine-mer peptide (13 non-redundant complexes across *HLA-A* and *HLA-B*: 1AO7, 1MI5, 1OGA, 2BNR, 3GSN, 3O4L, 3QDJ, 5NME, 6MTM, 6VMX, 7NME, 8CX4, and 8GON; Table S12). We use “solvent-exposed central positions” rather than “bulge,” which in structural biology denotes the markedly arched conformation of peptides of ten residues or more, whereas all analyses here are restricted to nine-mers. Using Biopython’s mmCIF parser and KD-tree neighbor search, heavy atoms (excluding hydrogens and waters) were partitioned into MHC class I heavy chain (255–310 residues), nine-mer peptide (*P*_1_*, . . . , P*_9_), and TCR *α/β* chains (105–254 residues). For each peptide residue *r* ∈ {1*, . . . ,* 9}, we recorded both pooled and per-structure heavy-atom contact counts (*c_r,_*_HLA_, *c_r,_*_TCR_) and fractional contact shares within 4.5 Å against the HLA groove versus the TCR, repeating the identical calculation restricted to peptide side-chain heavy atoms (excluding backbone N, C*α*, C, O, and OXT). Clone-verified human class I TCR cross-recognition records from IEDB [66] were filtered to classical two-field human *HLA-A/B/C* restriction, exact shared CDR3*β* or paired CDR3*αβ* amino-acid sequences, nine-mer peptides, and Hamming distance *d*_H_ ≥ 3 (1,307 pairs across 251 clones; Table S8). These verified pairs were evaluated across paired-chain CDR3*αβ* pairs (833 pairs), natural-organism non-synthetic CDR3*β* pairs (711 pairs), and natural human–pathogen pairs (127 pairs). Adapting Fonseca and Antunes [45], we mapped each amino acid to a Z-standardized 12-descriptor physicochemical vector and compared unweighted nine-mer root-mean-square distance against a central TCR contact-weighted distance (*w* = (0, 0, 0.50, 1.35, 1.50, 1.35, 0.85, 0.45, 0), giving zero weight to groove-buried P1, P2, and P9 and emphasizing central positions P4–P6), alongside unweighted and *w*-weighted symmetrized BLOSUM62 [79]. All scorers were evaluated against 100,000 non-cross-reactive IEDB nine-mer pairs (*d*_H_ ≥ 3) matched on identical HLA restriction and contrasted with unrestricted background pairs sampled across all alleles.

#### Proteome universes, per-allotype empirical rank equalization, and clinical viral conservation

We linked 20,414 reviewed canonical human proteins from UniProt (UP000005640) [76] to Ensembl genes and HPA v25 / GTEx v8 consensus transcriptomes [70, 77], defining top-1,000 expressed cohorts across skin, cerebral cortex, pancreas, skeletal muscle, colon, and lung (3,675 unique six-organ genes) plus a 500-gene low-expression comparator (*<* 0.5 normalized transcripts per million [nTPM]). Twelve reference human viral proteomes (HSV-1, HSV-2, VZV, EBV, HCMV, HHV-6B, KSHV, CVB4, EVA71, influenza A PR8, SARS-CoV-2, and HPV-16; 299,774 unique nine-mers) plus all nine-mers from the 20,414 human proteins sharing any central P3–P8 six-mer with those viral proteomes yielded 2,097,831 unique nine-mers scored across 126 global class I allotypes with NetMHCpan 4.2c [53] and MHCflurry 2.2.0 [49, 78]. Nominal binder motifs (*r_a,p_* ≤ 2.0%) on HLA-C exhibited higher sequence entropy and consequently lower Kullback–Leibler motif information content 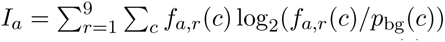, where *f_a,r_*(*c*) is the amino-acid frequency among nominal predicted binders for allotype *a* at position *r* and *p*_bg_(*c*) is the universe amino-acid frequency. To eliminate inter-locus binder-rate skew, we computed exact per-allotype empirical percentile ranks *R̃*_*a,p*_ = 100 · *N* ^−1^rank*_p_*(*r_a,p_*) from raw predictor rank *r_a,p_* across all *N* = 2, 097, 831 nine-mers for allotype *a* and peptide *p*, breaking boundary ties deterministically by lexicographic peptide index so every allotype at *R̃*_*a,p*_ ≤ 2.0% selects exactly 41,957 binders. Across the 3,675-gene six-organ panel paired with the 12 reference viruses, co-presented viral–human pairs required max(*R̃*_*a,s*_, *R̃*_*a,v*_) ≤ 2.0% alongside identical central positions P4–P7 (*s*_4_*_.._*_7_ = *v*_4_*_.._*_7_; uncalibrated *r_a,p_* ≤ 2.0% sensitivity in Table S11; cross-predictor comparisons in Tables S6, S7, S9, and S11; P3–P8 sensitivity in Table S2). Multi-isolate clinical conservation was quantified across 15 viral species comprising the 12 reference panel viruses plus external clinical RNA comparators HIV-1, HCV-1a, IAV-H3N2, and dengue serotypes 1 and 2 (17 isolate sets total, grouping IAV H1N1/H3N2 and DENV-1/2 by species). Homologous NCBI Virus clinical protein sequences sharing ≥ 65% overlap identity with species reference ORFs were aligned to record exact nine-mer conservation *C*_exact_, matched-form per-residue identity across P1–P9 and central P4–P7, P2/P9 groove-anchor conservation *C*_anc_, and P4–P8 TCR-facing central conservation *C*_tcr_ for each window.

### Six-organ peripheral immunopeptidomics, predicted multi-herpesvirus motif sharing, and organ RNA controls

Unmodified class I nine-mers identified at peptide-spectrum match *q* ≤ 0.01 across 51 pan-HLA (W6/32) runs from 13 donors across six benign peripheral organs in PRIDE PXD019643 [54] yielded 48,927 recovered records and a six-organ union of 21,497 distinct nine-mers (brain 5,103; colon 7,401; lung 15,974; skeletal muscle 2,550; pancreas 3,378; skin 3,040; Table S4). Within each organ, distinct eluted human nine-mers were matched against the rank-equalized screen for exact P4–P7 central-core identity and shared predicted HLA allotype compatibility with a herpesvirus nine-mer (organ match totals report per-organ distinct eluted ligands without pooling counts across organs, because the same peptide can appear in multiple tissues). Separately, in the rank-equalized 3,675-gene six-organ predicted human binder catalog, P4–P7 motif sharing across ≥ 5 herpesvirus species was compared against *M* = 999 independent viral-lineage simulations drawing each herpesvirus’s exact distinct four-mer vocabulary size |*B_v_*| without replacement from all 20^4^ = 160, 000 four-mers weighted by species-specific amino-acid product frequencies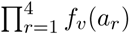. For single-cell expression illustration (Figure 5D), *RYR1* (ENSG00000196218) transcript abundances across myonuclei, myosatellite cells, and smooth muscle cells were read directly from the Human Protein Atlas single-cell RNA archive [70]. For transcript-augmented decoy benchmarks, we applied the NetMHCpan 4.2 EL training filter—excluding exact EL-positive, EL-background, and binding-affinity training records and any shared eight-mer with an EL-positive training peptide—retaining 3,419 peripheral nine-mers (15.90% of 21,497). We separately quantified exact (559; 561 including its combined presentation training set) and eight-mer (812; 844 including its combined presentation training set) overlaps with MHCflurry 2.2 binding-affinity and antigen-processing training sets. Across the 1,499 positive donor–organ–peptide observations in 35 HLA-typed peripheral specimens (11 distinct donors), we compared − log(min*_a_*_∈_*_Cd_ r_a,p_* + 0.01) with and without +0.5 log(1 + *A_p_*)—where *C_d_* denotes the donor’s resolved HLA alleles and *A_p_* denotes the corresponding organ’s HPA transcript abundance (nTPM) for the source gene of peptide *p*. Each positive observation was paired with five specimen-ligand-excluded nine-mer decoys sampled from the 3,675-gene six-organ panel either at random or matched within expression bins for the corresponding organ.

### Diploid coverage bounds, clinical HLA risk sets, and ERAP1/ERAP2 analyses

To avoid spuriously certain allele calls in ambiguous slash-delimited HLA typing calls (such as 02:01/06/30, denoting *HLA-A*02:01*, *\*02:06*, or *\*02:30*), our HLA parser expands every slash alternative within its allele family and preserves null-expression suffixes (updating carrier counts in Table 1 and joint bounds in Figure 4B, while Figures 3A–C use the original Abi-Rached et al. donor-call panels). For donor *d* in population *P* with unambiguously resolved in-panel alleles *C_d_*, expanded in-panel allele set *Q_d_*⊇ *C_d_* (comprising *C_d_* plus all compatible in-panel resolutions of slash-ambiguous calls), and untyped/out-of-panel indicator *u_d_*∈ {0, 1} relative to the 126-allotype panel H, conservative partial-identification diploid coverage bounds for allele set *A* ⊆ H are

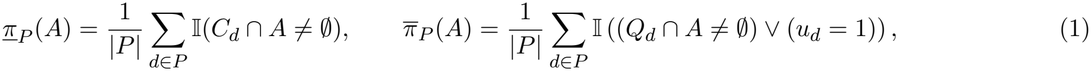

with formal validity proved in Document S1 Proposition S2 and independent Hardy–Weinberg checks run across 16 AFND regions [59, 61]. Eight published clinical class I risk-allele families and haplotype sets (Table 1) were evaluated on rank-equalized herpesvirus–organ pairs. For each set, we computed pairwise Jaccard co-presentation enrichment over non-risk alleles matched on the exact HLA locus pairs. We then compared bridging across eligible source pairs (≥ 2 reachable listed alleles) at Level 1 (one exact nine-mer pair), Level 2 (shared central positions P4–P7 across anchor-switched windows), and Level 3 (up to three non-overlapping pairs separated by ≥ 9 residues in both proteins), reporting both source-reachable and all-named-allele Level 3 counts. Chromosome 5q15 *ERAP1* /*ERAP2* association analyses tested eight functional *ERAP1* /*ERAP2* allotype and splice variables (summarizing the 13 coding and splice SNPs) against 93 polymorphic HLA class I features in 2, 504 Phase 3 donors (92 features in 2, 568 NYGC donors) via ordinary least-squares regression adjusted for population membership (partial regression). One-way intraclass correlations (ICC) of log_2_(perturbed*/*wild-type) fold-changes residualized for presenting allele, peptide length, and baseline abundance were estimated across quantifiable, strictly non-overlapping sibling nine-mers in PRIDE PXD066752, PXD056426, PXD012348, and PXD024109. These were complemented by binary sibling-depletion odds ratios (wild-type-only detection or ≥ 2-fold decrease; within-allele/length permutation tests), HAP1 three-peptide survival bootstraps assuming independent retention across wild-type abundance ranks 1–3 (*n* = 970 proteins), and fixed four-pair dependence bounds (Document S1 Section S4 and Table S10).

### Multiplicity-preserving null decompositions and exact submodular MILP panel optimization

For compatible source-protein pairs (*U, V*) with *k_UV_*= |J*_UV_* | candidate pairs and presenting HLA allotype set *S_j_* for each candidate pair *j* ∈ J*_UV_* , union breadth *B_UV_* = |⋃*_j_*_∈J_*_UV_* *S_j_*|, and widest single-pair breadth *E_UV_* = max*_j_*_∈J_*_UV_* |*S_j_*|, single-pair deficit *R_UV_* = *B_UV_* − *E_UV_*and aggregate fractional single-pair deficit *T* =Σ_k≥1_ *ω_k_T_k_* = ( Σ*_U,V_ R_UV_*)*/*(Σ *_U,V_ B_UV_*) satisfy an exact symmetric Kitagawa decomposition [80] across multiplicity strata Ω*_k_* = {(*U, V*) : |J*_UV_* | = *k*} with incidence weights *ω_k_* = (Σ_(_*_U,V_* _)∈Ω_*_k_ B_UV_*)*/*(Σ*_U,V_ B_UV_*) and stratum rates *T_k_* = (Σ_(_*_U,V_* _)∈Ω_*_k_ R_UV_*)*/*(Σ_(_*_U,V_* _)∈Ω_*_k_ B_UV_*) (*T*_1_ ≡ 0):

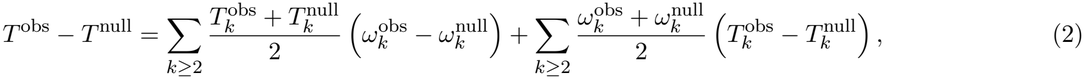

explaining why unconditioned peptide-bundle shuffling confounds within-stratum motif overlap with candidate-multiplicity clustering (proof in Document S1 Section S1). Under protein-specific supertype anchor probabilities *p_m_*(*U*) and *q_m_*(*V*) (*r_m_*(*U, V*) = *p_m_*(*U*)*q_m_*(*V*) across supertypes *m* = 1*, . . . , M*_sup_), two candidates sharing (*U, V*) exceed independent proteome candidates in expected supertype co-binding by 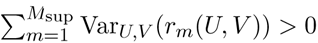 whenever Var*_U,V_* (*r_m_*(*U, V*)) *>* 0 for at least one supertype *m*, strictly lowering expected union breadth unless offset by negatively correlated internal domains (Document S1 Section S2). Conditional inference used *M* = 999 (499 for rank-equalized ladders) breadth-matched conditional resamples [81] and multi-chain Strona–Carstens Curveball Markov chains preserving exact candidate multiplicity per source-protein pair and molecular-pair mapping degree within each species block [82, 83] (4 chains, 1,600 Markov chain states, chain-convergence diagnostic split-*R̂* ≤ 1.0021). For resolved donor hit sets *D_j_* = {*d* ∈ D : *C_d_* ∩ *S_j_* ≠ ∅θ} across the diploid donor cohort D of size *N*_D_ = |D| = 2, 693, diploid donor coverage 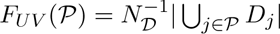 is normalized, monotone non-decreasing, and submodular, so *m*-step greedy selection G*_m_* over all candidate pairs in J*_UV_* satisfies [84]

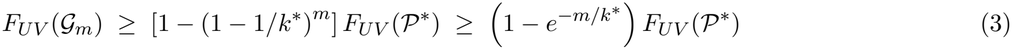

for any *k*^∗^-pair reference panel P^∗^, while exact minimum cardinality *k*^∗^*_UV_*(*c*) = min{|P| : *F_UV_* (P) ≥ *c F_UV_* (J*_UV_*)} is solved globally via binary mixed-integer linear programming (MILP) in HiGHS (Document S1 Section S3).

### Quantification and statistical analysis

Monte Carlo randomization *p*-values report two-sided inclusive Phipson–Smyth tail probabilities *p* = min{1, 2 min((*r*_≥_ + 1)*/*(*M* + 1), (*r*_≤_ + 1)*/*(*M* + 1))}, where *r*_≥_ and *r*_≤_ count the *M* simulated statistics greater than or equal to, or less than or equal to, the observed statistic [81]. Equal-budget selection benchmarks used 2,000 paired gene-cluster bootstrap resamples (0*/*2, 000 reported as *p <* 10^−3^) across three regimes. First, in 50-HLA ESCAPE-seq (49 driver genes pooled across mutations and disaggregated into 157 single mutation groups, 48 wild-type genes, and 46 MHCflurry eight-mer training-disjoint driver genes), we defined surface presentation by published enrichment *E >* 3.8 among candidates at nominal rank ≤ 2.0% and scored diploid coverage across 2,693 1000 Genomes donors. Second, in benign PXD019643 autopsy tissue MS (675 genes with NetMHCpan EL-filtered ligands), we scored MS recovery across the 13 HLA-typed donors. Third, in IEDB viral T-cell pools (79 proteins), we scored 1000 Genomes diploid coverage of confirmed epitope HLA restrictions. Within-population ERAP–HLA analyses used Benjamini–Hochberg false discovery rate control across all tested pairs, and protein-architecture regressions on observed-to-null HLA union breadth ratios used two-way

Huber–White covariance clustered on both human and viral source proteins. Exact sample sizes are reported in Table 1, Supplementary Tables S1–S12, and figure captions.

