## Supplementary material for "Conserved herpesvirus motifs converge on peripheral self-peptides across HLA diversity": Document S1: Supplemental Information


Mathematical proofs, Supplemental Figure S1, ERAP1/ERAP2 processing-sensitivity analysis (Sections S1–S4), and Supplemental Tables S1–S12 (Section S5)

---

#### S1 Exact Ratio Decomposition of Single-Pair HLA Deficit Ratio (STAR Methods Equation 2)

Let $\mathcal{C} = \{(U,V) : |\mathcal{J}_{UV}| \geq 1\}$ denote the collection of presentation-compatible human–viral source-protein pairs under a fixed presentation percentile cutoff $\tau$ and sequence-resemblance rule. Each $(U,V) \in \mathcal{C}$ has candidate multiplicity $k_{UV} = |\mathcal{J}_{UV}| \geq 1$, source-union HLA breadth $B_{UV} = |\bigcup_{j \in \mathcal{J}_{UV}} S_j| \geq 1$, widest single-pair HLA breadth $E_{UV} = \max_{j \in \mathcal{J}_{UV}} |S_j| \geq 1$, and single-pair replacement deficit $R_{UV} = B_{UV} - E_{UV} \geq 0$. Partition $\mathcal{C}$ by candidate multiplicity into strata $\Omega_k = \{(U,V) \in \mathcal{C} : k_{UV} = k\}$ for $k \in \{1, 2, \ldots, K\}$.

*Proof of Exact Ratio Decomposition.* For each stratum $k \geq 1$ in the observed proteome, define total union incidences $B_k^{\text{obs}} = \sum_{(U,V) \in \Omega_k^{\text{obs}}} B_{UV}$ and total replacement incidences $R_k^{\text{obs}} = \sum_{(U,V) \in \Omega_k^{\text{obs}}} R_{UV}$, with total incidences $B_\bullet^{\text{obs}} = \sum_{k \geq 1} B_k^{\text{obs}} > 0$. Setting stratum incidence weights $\omega_k^{\text{obs}} = B_k^{\text{obs}} / B_\bullet^{\text{obs}}$ and stratum replacement rates $T_k^{\text{obs}} = R_k^{\text{obs}} / B_k^{\text{obs}}$ (with $T_k^{\text{obs}} \equiv 0$ whenever $B_k^{\text{obs}} = 0$), we obtain the exact identity

$$T^{\text{obs}} = \frac{\sum_{(U,V) \in \mathcal{C}} R_{UV}}{\sum_{(U,V) \in \mathcal{C}} B_{UV}} = \frac{\sum_{k \geq 1} R_k^{\text{obs}}}{B_\bullet^{\text{obs}}} = \sum_{k \geq 1} \frac{B_k^{\text{obs}}}{B_\bullet^{\text{obs}}} \frac{R_k^{\text{obs}}}{B_k^{\text{obs}}} = \sum_{k \geq 1} \omega_k^{\text{obs}} T_k^{\text{obs}}. \tag{S1}$$

For $k = 1$, $\mathcal{J}_{UV} = \{j_1\}$ is a singleton, so $B_{UV} = |S_{j_1}| = E_{UV}$ and $R_{UV} = 0$ identically; hence $T_1^{\text{obs}} = 0$. Similarly, under any randomization ensemble with expected stratum union incidences $B_k^{\text{null}} = \mathbb{E}_0[\sum_{(U,V) \in \Omega_k} B_{UV}]$ ($\sum_{k \geq 1} B_k^{\text{null}} > 0$) and expected stratum replacement incidences $R_k^{\text{null}} = \mathbb{E}_0[\sum_{(U,V) \in \Omega_k} R_{UV}]$, define $\omega_k^{\text{null}} = B_k^{\text{null}} / \sum_{m \geq 1} B_m^{\text{null}}$ and $T_k^{\text{null}} = R_k^{\text{null}} / B_k^{\text{null}}$ symmetrically (with $T_k^{\text{null}} \equiv 0$ whenever $B_k^{\text{null}} = 0$, and $T_1^{\text{null}} = 0$ identically). The pooled null ratio of expectations satisfies $T^{\text{null}} = \sum_{k \geq 2} \omega_k^{\text{null}} T_k^{\text{null}}$.

Applying the symmetric Kitagawa algebraic identity [1] term-by-term for every $k \geq 2$ over the joint support $\{k \geq 2 : B_k^{\text{obs}} + B_k^{\text{null}} > 0\}$:

$$\omega_k^{\text{obs}} T_k^{\text{obs}} - \omega_k^{\text{null}} T_k^{\text{null}} = \frac{T_k^{\text{obs}} + T_k^{\text{null}}}{2} \big(\omega_k^{\text{obs}} - \omega_k^{\text{null}}\big) + \frac{\omega_k^{\text{obs}} + \omega_k^{\text{null}}}{2} \big(T_k^{\text{obs}} - T_k^{\text{null}}\big). \tag{S2}$$

Checking the right-hand side algebraically:

$$\begin{aligned} \frac{1}{2}\big(T_k^{\text{obs}} \omega_k^{\text{obs}} - T_k^{\text{obs}} \omega_k^{\text{null}} + T_k^{\text{null}} \omega_k^{\text{obs}} - T_k^{\text{null}} \omega_k^{\text{null}}\big) &+ \frac{1}{2}\big(\omega_k^{\text{obs}} T_k^{\text{obs}} - \omega_k^{\text{obs}} T_k^{\text{null}} + \omega_k^{\text{null}} T_k^{\text{obs}} - \omega_k^{\text{null}} T_k^{\text{null}}\big) \\ &= \omega_k^{\text{obs}} T_k^{\text{obs}} - \omega_k^{\text{null}} T_k^{\text{null}}, \end{aligned} \tag{S3}$$

because the four cross-product terms $\pm \frac{1}{2} T_k^{\text{obs}} \omega_k^{\text{null}}$ and $\pm \frac{1}{2} T_k^{\text{null}} \omega_k^{\text{obs}}$ cancel identically. Summing over $k \geq 2$ (since $T_1^{\text{obs}} = T_1^{\text{null}} = 0$ eliminates the $k = 1$ summand) yields Equation (2) of the main text with zero approximation error. (On any stratum $k$ empty in one ensemble but populated in the other, both the $T_k \equiv 0$ convention and carrying over the populated ensemble's rate leave the summand $\omega_k^{\text{obs}} T_k^{\text{obs}} - \omega_k^{\text{null}} T_k^{\text{null}}$ identically invariant.) Finally, when comparing the pooled ratio of expectations $T^{\text{null}} = \mathbb{E}_0[R_\bullet] / \mathbb{E}_0[B_\bullet]$ against the expected replicate ratio $\overline{T}^{\text{MC}} = \mathbb{E}_0[R_\bullet / B_\bullet]$ (assuming $B_\bullet > 0$ almost surely), the identity $\mathbb{E}_0[R_\bullet] = \mathbb{E}_0[T B_\bullet] = \overline{T}^{\text{MC}} \mathbb{E}_0[B_\bullet] + \text{Cov}_0(T, B_\bullet)$ yields the exact estimand difference $\delta_{\text{Jensen}} = T^{\text{null}} - \overline{T}^{\text{MC}} = \text{Cov}_0(T, B_\bullet) / \mathbb{E}_0[B_\bullet]$ ($|\delta_{\text{Jensen}}| < 10^{-5}$ across all six 24-allotype benchmark runs). $\square$

**Why marginal peptide-bundle permutation induces positive empirical compositional bias.** In the observed proteome, paralogous repeat families, coiled-coil heptads, and shared sequence biases concentrate multiple central-core matches into the same protein pairs $(U, V)$, shifting probability mass out of singleton strata $\Omega_1$ into multi-candidate strata $\Omega_{k \geq 2}$ relative to unconditioned marginal bundle permutations ($\sum_{k \geq 2} \omega_k^{\text{obs}} > \sum_{k \geq 2} \omega_k^{\text{null}}$, equivalently $\omega_1^{\text{obs}} < \omega_1^{\text{null}}$). Because $T_1 = 0$ identically whereas $T_k \geq 0$ for $k \geq 2$, transferring substantial weight from $k = 1$ into $\Omega_{k \geq 2}$ produced a positive composition term $\sum_{k \geq 2} \bar{T}_k (\omega_k^{\text{obs}} - \omega_k^{\text{null}}) > 0$ across all six 24-allotype runs (Table S9), masking negative within-stratum HLA complementarity (negative aggregate rate terms in five runs and $+0.00$ pp in the complexity-filtered run). Degree-preserving Curveball randomization holds every source pair's candidate multiplicity $k_{UV}$ and every molecular pair's mapping degree strictly fixed (eliminating $k = 1 \leftrightarrow k \geq 2$ row-multiplicity clustering shifts, though trades within $k \geq 2$ can still alter union breadths $B_{UV}$), whereas breadth-matched conditional resampling holds each source pair's candidate multiplicity $k_{UV}$ and constituent breadth profile $(|S_{j_1}|, \ldots, |S_{j_k}|)$ fixed within each source pair (keeping $B_1$ identical while allowing molecular-pair mapping degrees to vary). Across the five primary benchmark runs, both conditional nulls remove the row-multiplicity clustering bias and reveal intra-protein motif redundancy, while the stricter P3–P8 six-residue core sensitivity shows a small, non-significant deficit (conditional ratio 0.988, $p = 0.944$; Curveball $p = 1.000$; Figure S1 and Table S9).

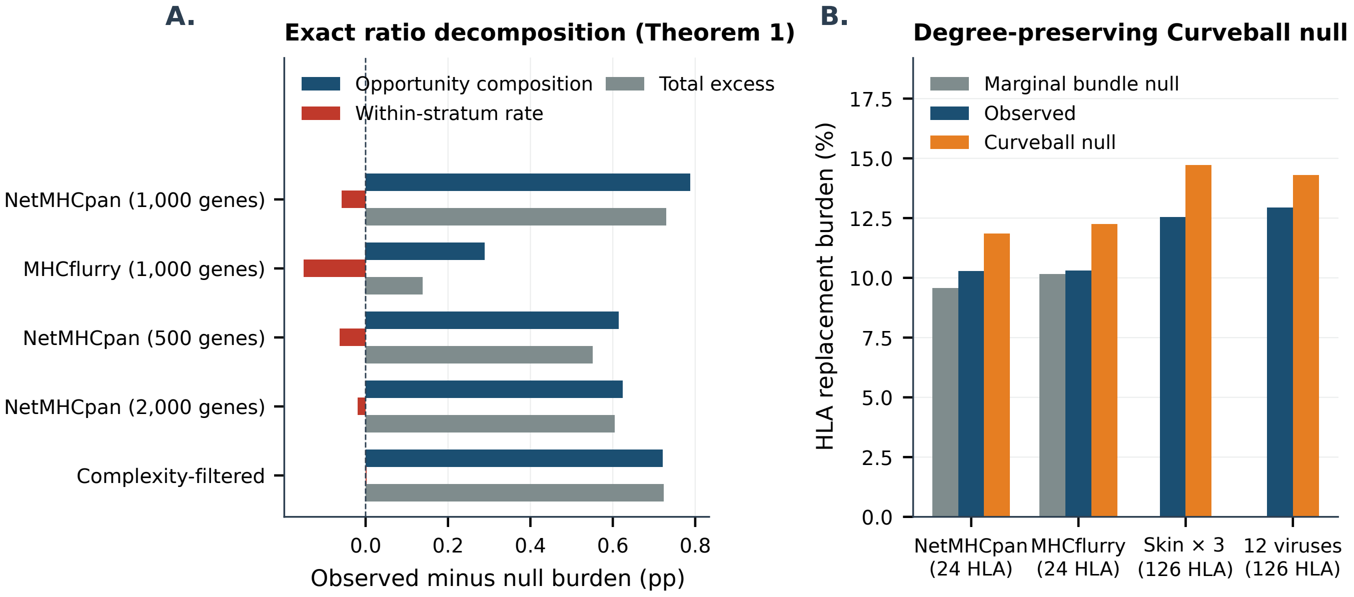


**Figure S1. Exact Kitagawa ratio decomposition and degree-preserving Curveball reversal. A.** Exact decomposition (STAR Methods Equation 2) across five primary 24-allotype unconditioned bundle-shuffling benchmarks (plus the stricter P3–P8 six-residue core sensitivity in Table S9), partitioning total observed-minus-null replacement burden (gray) into candidate-clustering opportunity composition (deep blue) and within-stratum HLA complementarity (red). **B.** Comparison of observed replacement burden ($T^{\text{obs}}$, deep blue) against unconditioned marginal bundle permutations (gray, 24 allotypes) and exact degree-preserving Curveball nulls ($T^{\text{CB}}$, warm orange) across 24-allotype and 126-allotype screens.

### S2 Compositional Intra-Protein Redundancy and Curveball Uniformity

*Formal Statement and Proof of Compositional Intra-Protein Redundancy.* Partition HLA binding specificities into $M \geq 2$ supertype classes [2]. Consider a stylized pre-filter generative model in which a human nine-mer $s$ from protein $U$ binds supertype $m$ with protein-specific anchor probability $p_m(U) \in [0, 1]$, and a viral nine-mer $v$ from protein $V$ binds supertype $m$ independently with anchor probability $q_m(V) \in [0, 1]$, where human and viral proteins are sampled independently before presentation filtering with $\mathbb{E}_U[p_m(U)] = \mu_{p,m}$, $\mathbb{E}_V[q_m(V)] = \mu_{q,m}$, $\sigma_{p,m}^2 = \text{Var}_U(p_m(U))$, and $\sigma_{q,m}^2 = \text{Var}_V(q_m(V))$. Conditional on $(U, V)$, a candidate pair $j = (s, v)$ is jointly compatible with supertype $m$ with probability $r_m(U, V) = p_m(U) q_m(V)$; assume supertype indicators are either mutually exclusive single-supertype events or conditionally independent Bernoulli indicators across $m \in \{1, \ldots, M\}$, so that $\mathbb{E}[|S_{j_1} \cap S_{j_2}| \mid U, V] = \sum_{m=1}^{M} r_m(U, V)^2$

for two conditionally independent draws $j_1, j_2$ from $(U, V)$.

Compare two pairs $j_1, j_2$ drawn conditionally from the same random source pair $(U, V)$ against two independent pairs $j'_1, j'_2$ drawn from distinct independent source pairs $(U_1, V_1)$ and $(U_2, V_2)$ having identical marginal supertype probability $\bar{r}_m = \mathbb{E}_{U,V}[r_m(U, V)] = \mu_{p,m}\mu_{q,m}$ and identical expected single-pair breadth $\mathbb{E}[|S_j|] = \sum_{m=1}^{M} \bar{r}_m$. Averaging over $(U, V)$, the excess probability of redundant co-binding on supertype $m$ equals

$$
\begin{aligned}
\mathbb{E}_{U,V}\big[r_m(U, V)^2\big] - \bar{r}_m^2 &= \mathrm{Var}_{U,V}\big(p_m(U)q_m(V)\big) \\
&= \mathbb{E}[p_m(U)^2]\mathbb{E}[q_m(V)^2] - \mu_{p,m}^2\mu_{q,m}^2 \\
&= \big(\mu_{p,m}^2 + \sigma_{p,m}^2\big)\big(\mu_{q,m}^2 + \sigma_{q,m}^2\big) - \mu_{p,m}^2\mu_{q,m}^2 \\
&= \mu_{q,m}^2\sigma_{p,m}^2 + \mu_{p,m}^2\sigma_{q,m}^2 + \sigma_{p,m}^2\sigma_{q,m}^2 \ \geq \ 0,
\end{aligned}
\tag{S4}
$$

with strict inequality whenever $\mathrm{Var}_{U,V}(r_m(U, V)) = \mu_{q,m}^2\sigma_{p,m}^2 + \mu_{p,m}^2\sigma_{q,m}^2 + \sigma_{p,m}^2\sigma_{q,m}^2 > 0$. Because $|S_{j_1} \cup S_{j_2}| = |S_{j_1}| + |S_{j_2}| - |S_{j_1} \cap S_{j_2}|$ and both ensembles have identical marginal expectation $\mathbb{E}[|S_j|] = \sum_{m=1}^{M} \bar{r}_m$, taking expectations across $(U, V)$ yields

$$
\mathbb{E}_{U,V}\big[|S_{j_1} \cup S_{j_2}|\big] - \mathbb{E}\big[|S_{j'_1} \cup S_{j'_2}|\big] = -\sum_{m=1}^{M}\Big(\mu_{q,m}^2\sigma_{p,m}^2 + \mu_{p,m}^2\sigma_{q,m}^2 + \sigma_{p,m}^2\sigma_{q,m}^2\Big) < 0, \tag{S5}
$$

establishing strictly smaller population-averaged union breadth for co-protein pairs whenever at least one supertype exhibits nonzero joint anchor variance $\mathrm{Var}_{U,V}(r_m(U, V)) > 0$.

As a domain-mixture extension, suppose protein $U$ comprises $D \geq 2$ equally weighted biophysical domains (for example, hydrophobic transmembrane segments and hydrophilic cytosolic segments) with domain-level anchor profiles $p^{(1)}(U), \ldots, p^{(D)}(U)$ having marginal protein average $\bar{p}_m(U) = D^{-1}\sum_{d=1}^{D} p_m^{(d)}(U)$ and negative inter-domain covariance $\mathbb{E}[p_m^{(d_1)} p_m^{(d_2)}] < \mathbb{E}[\bar{p}_m(U)^2]$ for $d_1 \neq d_2$. When $j_1$ and $j_2$ are drawn from distinct domains $d_1 \neq d_2$, expected co-binding $\sum_m \mathbb{E}[p_m^{(d_1)} p_m^{(d_2)}]\mathbb{E}[q_m(V)^2]$ drops below homogeneous intra-protein sampling ($\sum_m \mathbb{E}[\bar{p}_m(U)^2]\mathbb{E}[q_m(V)^2]$), attenuating motif overlap and motivating the empirical multivariable association between internal hydropathy SD and conditional union breadth reported in the Results section of the main text. $\square$

**Proposition S1** (Stationarity and Exact Degree Preservation of Curveball Bipartite Randomization)**.** *Let* $\mathbf{M} \in \{0, 1\}^{N_S \times N_J}$ *denote the observed incidence matrix linking compatible source-protein pairs* $i \in \{1, \ldots, N_S\}$ *to compatible molecular pairs* $j \in \{1, \ldots, N_J\}$*, partitioned into viral-species row blocks* $\mathcal{B}_1, \ldots, \mathcal{B}_S$ *(a single block when unblocked), with row sums* $k_i = \sum_j M_{ij}$ *(candidate multiplicity of source pair* $i$*) and blockwise column sums* $d_j^{(b)} = \sum_{i \in \mathcal{B}_b} M_{ij}$ *(summing globally to* $d_j = \sum_i M_{ij}$*). Let* $\mathcal{M}(\mathbf{k}, \{\mathbf{d}^{(b)}\})$ *denote the finite set of all* $N_S \times N_J$ *binary matrices sharing exact row sums* $\mathbf{k}$ *and blockwise column sums* $\{\mathbf{d}^{(b)}\}$ *(reducing to* $\mathcal{M}(\mathbf{k}, \mathbf{d})$ *for a single block). If every block has* $|\mathcal{B}_b| < 2$*, define the identity transition (*$\mathcal{M}$ *is a singleton). Otherwise, each Curveball step draws an unordered pair of rows* $\{i_1, i_2\}$ *from a block with* $|\mathcal{B}_b| \geq 2$ *(selecting block* $b$ *with probability proportional to* $\binom{|\mathcal{B}_b|}{2}$ *and a pair uniformly within* $\mathcal{B}_b$*), identifies their symmetric-difference column sets* $\Delta_{1\setminus 2} = \{j : M_{i_1 j} = 1, M_{i_2 j} = 0\}$ *and* $\Delta_{2\setminus 1} = \{j : M_{i_1 j} = 0, M_{i_2 j} = 1\}$*, and uniformly partitions* $\Delta_{1\setminus 2} \cup \Delta_{2\setminus 1}$ *into replacement sets of identical sizes* $|\Delta_{1\setminus 2}|$ *and* $|\Delta_{2\setminus 1}|$*. Because replacing* $\Delta_{1\setminus 2}, \Delta_{2\setminus 1}$ *inside block* $\mathcal{B}_b$ *preserves both row sums and blockwise column sums, the transition stays in* $\mathcal{M}(\mathbf{k}, \{\mathbf{d}^{(b)}\})$*. Transition probabilities are symmetric, and every minimal* $2 \times 2$ *alternating-cycle switch within each block* $\mathcal{B}_b$ *connects that block's fiber by Ryser's theorem [3, 4], so product moves connect all of* $\mathcal{M}(\mathbf{k}, \{\mathbf{d}^{(b)}\})$*. Positive holding probability from identity partitions yields aperiodicity; hence the Markov chain is irreducible, symmetric, and aperiodic, converging to the unique uniform stationary distribution on* $\mathcal{M}(\mathbf{k}, \{\mathbf{d}^{(b)}\})$ *while keeping every molecular pair's 126-allotype compatibility vector* $S_j$*, global column degree* $d_j$*, and source pair's candidate count* $k_i$ *strictly invariant (without fixing per-row breadth profiles or shared-peptide source restrictions).*

### S3 Proof of Submodular Coverage Guarantee (STAR Methods Equation 3) and Conservative Partial-Identification Bounds

*Proof of Submodular Coverage Guarantee and Exact MILP Formulation.* Fix a source-protein pair $(U, V)$ with candidate set $\mathcal{J}_{UV} = \{1, \ldots, k\}$, non-empty donor cohort $\mathcal{D} = \{1, \ldots, N\}$ ($N > 0$), and donor hit sets $D_j \subseteq \mathcal{D}$ for each $j \in \mathcal{J}_{UV}$. For $\mathcal{P} \subseteq \mathcal{J}_{UV}$, $F_{UV}(\mathcal{P}) = N^{-1}|\bigcup_{j\in\mathcal{P}} D_j|$. Clearly $F_{UV}(\emptyset) = 0$, and $\mathcal{A} \subseteq \mathcal{B} \implies \bigcup_{a\in\mathcal{A}} D_a \subseteq \bigcup_{b\in\mathcal{B}} D_b \implies F_{UV}(\mathcal{A}) \leq F_{UV}(\mathcal{B})$ (monotonicity). For any $\mathcal{A} \subseteq \mathcal{B} \subseteq \mathcal{J}_{UV}$ and $j \notin \mathcal{B}$, define the marginal coverage sets $M(j \mid \mathcal{A}) = D_j \setminus \bigcup_{a\in\mathcal{A}} D_a$ and $M(j \mid \mathcal{B}) = D_j \setminus \bigcup_{b\in\mathcal{B}} D_b$. Because $\bigcup_{a\in\mathcal{A}} D_a \subseteq \bigcup_{b\in\mathcal{B}} D_b$, taking complements inside $D_j$ gives $M(j \mid \mathcal{B}) \subseteq M(j \mid \mathcal{A})$, whence

$$F_{UV}(\mathcal{A} \cup \{j\}) - F_{UV}(\mathcal{A}) = \frac{|M(j \mid \mathcal{A})|}{N} \geq \frac{|M(j \mid \mathcal{B})|}{N} = F_{UV}(\mathcal{B} \cup \{j\}) - F_{UV}(\mathcal{B}), \tag{S6}$$

establishing submodularity. Part (1) then follows directly from the classical theorem of Nemhauser, Wolsey, and Fisher [5] for non-negative monotone submodular set functions: for any non-empty panel $\mathcal{P}^*$ of size $k^* \geq 1$ with coverage $F^* = F_{UV}(\mathcal{P}^*)$ and the $m$-step greedy forward panel $\mathcal{G}_m$, at step $t+1$, $\max_j [F_{UV}(\mathcal{G}_t \cup \{j\}) - F_{UV}(\mathcal{G}_t)] \geq (k^*)^{-1}[F^* - F_{UV}(\mathcal{G}_t)]$, which by induction gives $F_{UV}(\mathcal{G}_m) \geq [1 - (1 - 1/k^*)^m]F^* \geq (1 - e^{-m/k^*})F^*$.

For Part (2), let $U_{\mathcal{D}} = \bigcup_{j=1}^{k} D_j$ denote the union of covered donors ($|U_{\mathcal{D}}| = M_U$). If $M_U = 0$, $F_{UV}(\mathcal{J}_{UV}) = 0$ and the minimum cardinality is $k^*_{UV}(c) = 0$. For $M_U \geq 1$, re-index $d \in \{1, \ldots, M_U\}$ and let $H_{jd} = \mathbb{I}(d \in D_j) \in \{0, 1\}$. Introduce binary decision variables $x_j \in \{0, 1\}$ ($j = 1, \ldots, k$, indicating inclusion of molecular pair $j$ in the panel) and $y_d \in \{0, 1\}$ ($d = 1, \ldots, M_U$, indicating coverage of donor $d$). For any target retention fraction $c \in (0, 1]$, consider the binary mixed-integer linear program (MILP):

$$k^*_{UV}(c) = \min_{x\in\{0,1\}^k,\, y\in\{0,1\}^{M_U}} \quad \sum_{j=1}^{k} x_j \tag{S7}$$

$$\text{subject to} \quad y_d \leq \sum_{j=1}^{k} H_{jd} x_j \qquad \forall d \in \{1, \ldots, M_U\}, \tag{S8}$$

$$\sum_{d=1}^{M_U} y_d \geq \lceil cM_U \rceil. \tag{S9}$$

For any binary vector $x \in \{0, 1\}^k$, constraint (S8) with $y_d \in \{0, 1\}$ forces $y_d = 0$ whenever $\sum_j H_{jd} x_j = 0$ (donor $d$ uncovered) and permits $y_d = 1$ if and only if $\sum_j H_{jd} x_j \geq 1$ (donor $d \in \bigcup_{j:x_j=1} D_j$). Thus a feasible $y$ satisfying (S9) exists if and only if $|\bigcup_{j:x_j=1} D_j| \geq \lceil cM_U \rceil$, i.e., $F_{UV}(\{j : x_j = 1\}) \geq c\, F_{UV}(\mathcal{J}_{UV})$. Relaxing $y_d \in [0, 1]$ (and compressing identical donor columns into weighted constraints $y_g \leq \sum_j H_{jg} x_j$ with $\sum_g w_g y_g \geq \lceil cM_U \rceil$ in SciPy's HiGHS MILP solver) preserves the identical optimum $k^*_{UV}(c)$ because $x \in \{0, 1\}^k$ implies $\sum_j H_{jd} x_j \in \mathbb{Z}_{\geq 0}$, so rounding any fractional $y_d \in (0, 1]$ on covered donors up to 1 strictly preserves feasibility without altering $\sum_j x_j$. Notice for $c = 1.0$, $y_d = 1$ is forced for all $d = 1, \ldots, M_U$, reducing (S8)–(S9) to the classical exact binary set-cover program $\min\{\mathbf{1}^\top x : \mathbf{H}^\top x \geq \mathbf{1},\, x \in \{0, 1\}^k\}$. $\square$

**Proposition S2** (Validity of Conservative Partial-Identification Diploid Coverage Bounds)**.** *For donor $d$ with true six-allele class I genotype $G^*_d$, suppose panel $\mathcal{H}$ observes certainly present in-panel alleles $C_d \subseteq G^*_d \cap \mathcal{H}$, possible in-panel alleles $Q_d \subseteq \mathcal{H}$ ($C_d \subseteq Q_d$) collected from all unambiguous and slash-ambiguous calls overlapping $\mathcal{H}$, and an observed missing/out-of-panel flag $u_d \in \{0, 1\}$ set to $1$ whenever any locus slot is untyped, unmapped, or carries an ambiguous alternative outside $\mathcal{H}$ (so $u_d = 0 \implies G^*_d \subseteq Q_d$, because every slot is typed as in-panel calls or in-panel ambiguities). For any compatibility set $A \subseteq \mathcal{H}$ extended to out-of-panel alleles by an unknown compatibility subset $A_{\text{out}} \subseteq \mathcal{H}_{\text{all}} \setminus \mathcal{H}$, true donor coverage $Z^*_d(A \cup A_{\text{out}}) = \mathbb{I}\big(G^*_d \cap (A \cup A_{\text{out}}) \neq \emptyset\big)$ satisfies*

$$\mathbb{I}(C_d \cap A \neq \emptyset) \leq Z^*_d(A \cup A_{\text{out}}) \leq \mathbb{I}\big((Q_d \cap A \neq \emptyset) \vee (u_d = 1)\big) \tag{S10}$$

*pointwise for every donor $d$: if $C_d \cap A \neq \emptyset$ then $G^*_d \cap A \neq \emptyset$ implies $Z^*_d = 1$; conversely, if $Q_d \cap A = \emptyset$ and $u_d = 0$, then $G^*_d \subseteq Q_d \subseteq \mathcal{H} \setminus A$ implies $G^*_d \cap (A \cup A_{\text{out}}) = \emptyset$ and $Z^*_d = 0$. Averaging over $d \in P$ yields valid conservative partial-identification bounds $[\underline{\pi}_P(A), \overline{\pi}_P(A)]$ conditional on the compatibility model (where $\mathbb{I}(C_d \cap A \neq \emptyset)$ is conservative whenever an ambiguous in-panel slot has all alternatives in $A$, and ratios of lower bounds $\underline{\pi}_P^{\text{oracle}}/\underline{\pi}_P^{\text{union}}$ summarize resolved-allele coverage retention). For any two cohorts $P_A$ and $P_B$, the sharp partial-identification interval for the between-cohort coverage difference $\pi^*_{P_A} - \pi^*_{P_B}$ is $[\underline{\pi}_{P_A} - \overline{\pi}_{P_B},\, \overline{\pi}_{P_A} - \underline{\pi}_{P_B}]$, rather than the difference of lower bounds; across the full-catalog rank-equalized source-union bounds (Table S11B), all pairwise continental difference intervals span zero (e.g., EUR minus SAS $[-12.0, +8.8]$ pp; EUR minus AFR $[-16.4, +9.0]$ pp).*

### S4 Supplementary *ERAP1/ERAP2* Processing-Sensitivity Analysis

Endoplasmic reticulum aminopeptidases 1 and 2 (*ERAP1* and *ERAP2*, chromosome 5q15) trim N-extended precursor peptides inside the endoplasmic reticulum and vary substantially in enzymatic activity across human populations [6–10]. To evaluate how aminopeptidase polymorphism interacts with diploid *HLA-A*, *HLA-B*, and *HLA-C* presentation coverage as a supplementary processing-sensitivity analysis, we separated three empirical steps: (i) population-genetic association screens in 1000 Genomes cohorts, (ii) residualized within-protein correlations in four isogenic *ERAP1/ERAP2* mass-spectrometry (MS) perturbation cohorts, and (iii) exploratory scenario projections onto donor genotypes (Table S10).

**Population-genetic association screen and continental stratification across 1000 Genomes cohorts.** We extracted 13 functional coding and splice SNPs spanning the canonical ten-SNP *ERAP1* allotype definition (rs72773968 through rs27044, including rs30187 K528R) and *ERAP2* (rs2248374 null-splice and rs2549782 K392N, in 100.0% linkage disequilibrium across 5,008 phased chromosomes). Genotypes were drawn from official EBI Phase 3 GRCh37 VCFs ($n = 2,504$ Phase 3 samples overlapping the 2,693-sample Abi-Rached et al. HLA cohort [11], excluding 189 related or additional IGSR records) and NYGC high-coverage GRCh38 VCFs ($n = 2,568$ overlapping samples; unphased genotype concordance 0.9992–1.0000 across all 13 SNPs). Testing eight functional *ERAP1/ERAP2* variables against 93 HLA features in Phase 3 (14 supertypes, 75 common resolved allotypes with $\geq 1\%$ carrier frequency, and four donor-level susceptibility summaries; 744 tests total, 736 in NYGC) yielded 54/744 unadjusted global correlations at Benjamini–Hochberg $q < 0.05$ driven by continental allele-frequency co-variation (such as *ERAP1* Hap2 with HLA-B*46:01, $r = +0.178$, $p = 2.56 \times 10^{-19}$, and *ERAP1* Hap10 with HLA-A*02:01, $r = +0.146$, $p = 1.97 \times 10^{-13}$). After adjusting for the five continental superpopulations or the 26 populations via ordinary least-squares regression adjusted for population membership (partial regression), 0/744 tested linear associations in Phase 3 ($\min q = 0.341$, maximum within-26-population partial $R^2 = 4.5 \times 10^{-3}$) and 0/736 in NYGC (maximum partial $R^2 = 4.0 \times 10^{-3}$) passed $q < 0.05$. Continental *ERAP* frequencies diverge steeply: *ERAP2*-null homozygosity (rs2248374 G|G) spans 13.1% (LWK) to 44.7% (MSL) across the 26 populations (26.8% EUR, 28.0% SAS, 28.2% EAS, 34.9% AMR, 37.7% AFR; $\chi^2 = 23.9$, $p = 8.27 \times 10^{-5}$), and hypoactive *ERAP1* Hap10 carrier rates span 7.0% in AFR (11.5% EAS, 12.3% SAS, 23.9% AMR) to 40.0% in EUR ($\chi^2 = 253.6$, $p = 1.08 \times 10^{-53}$). Consequently, expanding ambiguous slash-delimited HLA calls to report certain-to-possible bounds (59 of 2,693 donors had at least one formerly certain allele reclassified as ambiguous), functional *ERAP2* carriage alone was similar between EUR (73.16%) and SAS (71.98%), whereas requiring both HLA-A*02:01 carriage (52.1% EUR vs. 6.7% SAS, 33/489 Phase 3 samples) and functional *ERAP2* competence (rs2248374 A-allele carrier) lowers joint carrier bounds from 39.36%–39.96% (198–201/503) in EUR to 22.48%–23.05% in AMR, 13.77%–14.22% in AFR, 11.11%–11.51% in EAS, and 4.29%–4.50% (21–22/489) in SAS (17.73%–18.17% pooled, 444–455/2,504; Table S10A).

**Residualized within-protein correlations in isogenic *ERAP1/ERAP2* perturbation MS cohorts.** To examine within-protein co-variation of aminopeptidase perturbation across non-overlapping sibling peptides, we reanalyzed 29,365 uniquely mapped canonical human 8–14-mer MS ligands with resolved N-terminal flanking residue $P{-}1$ across four isogenic perturbation cohorts: A-375 melanoma cells expressing *ERAP1* Hap10 versus hyperactive Hap2 (PXD066752) [9], HAP1 CRISPR *ERAP1* knockout versus wild type (PXD056426) [8], 721.221-HLA-B*51:01 wild-type, *ERAP1*-knockout, *ERAP2*-knockout, and same-genotype double-knockout clonal lines c1 versus c19 (PXD012348) [6], and SILAC CRISPR *ERAP2*-knockout versus wild-type lymphoblastoid cells profiled by pan-class-I W6/32 and sequential HLA-A*29:02 immunoprecipitation (PXD024109) [7]. Residualizing $\log_2(\text{perturbed/WT})$ intensity ratios for assigned HLA allele, peptide length, and $\log_{10}$ wild-type abundance yielded small one-way intraclass correlations (ICC) across strictly non-overlapping sibling nine-mers: $-0.057$ to $+0.071$ across all three *ERAP1* systems (within-allele/length permutation $p \geq 0.234$) and $+0.047$ to $+0.093$ across the *ERAP2* arms ($p \geq 0.082$ on strict nine-mers). Matched strictly to nine-mers, the identical-genotype double-knockout clonal control (c1 versus c19) gave ICC $= +0.096$ ($n = 71$ proteins, $p = 0.450$), closely bracketing the active strict nine-mer perturbations, whereas across all 8–14-mers the clonal control reached ICC $= +0.296$ ($n = 131$ proteins) versus $-0.035$ to $+0.096$ in active perturbations (with zero $\geq$ 10-mer length shift in the clonal control, OR $= 1.07$, $p = 0.856$, against OR $= 1.30$–$4.76$ across active *ERAP1/ERAP2* perturbations; Table S10B). Biochemical N-terminal P1 cleavage weights showed small intra-protein clustering (ICC $= -0.067$ to $+0.152$ across all six active arms; $-0.048$ to $+0.029$ across the three high-depth cohorts

A-375, HAP1, and SILAC W6/32). In empirical multi-ligand protein subsets (ranging from $n = 8$–$10$ proteins in 721.221-B*51:01 to $n = 241$ in SILAC W6/32 and $n = 970$ in HAP1), the fraction of proteins retaining at least one non-depleted nine-mer increased mechanically with panel size $m = 1 \to 2 \to 3$, rising from 71.9% to 93.8% and 96.9% in A-375 Hap10/Hap2 ($n = 32$) and from 74.7% to 90.5% and 97.9% in SILAC W6/32 *ERAP2* knockout ($n = 241$; Table S10B). However, binary sibling-depletion odds ratios on wild-type-presented, non-overlapping nine-mers (wild-type-only detection or $\geq 2$-fold loss) revealed significant co-depletion in two *ERAP2*-knockout contrasts—SILAC W6/32 (OR $= 1.48$, within-allele/length permutation $p = 0.002$) and 721.221-B*51:01 *ERAP2*-KO (OR $= 3.81$, $p = 0.012$)—while the remaining six contrasts showed $p \geq 0.234$ (Figure 4D). In the largest three-peptide cohort (HAP1 *ERAP1*-KO, $n = 970$ proteins, rank-specific retention 41.96%, 32.37%, and 23.30%), observed three-peptide survival was 67.42% versus 69.89% expected assuming independent retention across wild-type abundance ranks 1–3, a paired difference of $-2.47$ percentage points (protein-bootstrap 95% CI [-4.13, -0.76], consistent across 10,000 resamples $[-4.143, -0.789]$; Figure 5C).

**Terminal motif frequencies and exploratory MS-calibrated scenario projections.** Across our 1,000-skin-gene $\times$ 3-alphaherpesvirus NetMHCpan benchmark ($32,679$ compatible source-protein pairs; $1,429$ carrying an HLA-A*02:01-compatible pair), sequence-predicted top-breadth single pairs frequently carried N-terminal and flanking residues that modulate *ERAP1/ERAP2* processing: 24.5% carried $\mathrm{P1} \in \{\mathrm{R}, \mathrm{K}\}$ (associated with wild-type *ERAP2* over-trimming in SILAC W6/32, OR $= 3.82$, $p = 5.14 \times 10^{-63}$), 21.1% carried $\mathrm{P}{-1} \in \{\mathrm{R}, \mathrm{K}\}$ (associated with *ERAP2*-knockout depletion, OR $= 1.72$, $p = 6.31 \times 10^{-7}$), and 59.0% carried *ERAP1*-favorable hydrophobic/aliphatic P1 residues (associated with hyperactive Hap2 over-trimming in A-375, OR $= 2.05$, $p = 2.48 \times 10^{-5}$). As an exploratory scenario projection applying human-cell MS survival weights to single HLA-A*02:01-nominated pairs across the 2,504 Phase 3 donors, mean diploid HLA compatibility (51.3% pooled: 62.5% EUR, 61.1% AMR, 50.7% EAS, 46.1% AFR, 40.7% SAS) fell to 35.5% under strict *ERAP2* dependence (47.3% EUR vs. 29.1% AFR and 28.3% SAS), 29.5% under strict *ERAP1* Hap2 over-trimming (45.9% EUR vs. 17.5% EAS), and 19.0% under logistic survival probabilities calibrated to SILAC W6/32 and A-375 nine-mer MS rates (23.1% EUR vs. 15.0% SAS; Table S10A). Under this exploratory scenario across multi-candidate source pairs ($k_{UV} \geq 3$, $n = 2,871$ overall; $n = 1,864$ strictly non-overlapping), expanding HLA-only diploid submodular panels from $m = 1$ to $m = 4$ raised modeled joint coverage from 14.36% to 22.71% ($+8.35$ percentage points; equal-budget breadth ranking yielded 22.67%, a 0.042-point difference under the baseline independent-pair model). Because $880/2,871$ fixed four-pair panels reused a constituent peptide, counting each reused trimming event once adjusted projected coverage to 22.34%, and varying cross-pair dependence at fixed pair marginals yielded dependence bounds of 19.05%–25.24% (Figure 5B). Adding MS-calibrated donor *ERAP1/ERAP2* survival weights to the submodular objective shifted modeled coverage by $+0.35$ to $+0.43$ percentage points overall and $+0.21$ to $+0.24$ percentage points on strictly non-overlapping source pairs while trading 0.14 to 0.45 percentage points of unweighted HLA reach.

### S5 Supplementary Tables S1–S12

**Table S1. Cross-viral architecture and experimental assay support across 12 human viruses.** Results shown for the 1,000-gene human skin universe across 126 global HLA class I allotypes (NetMHCpan 4.2, EL percentile $\leq 2$, exact central positions 4–7). HLA gap reports unweighted 126-allotype single-pair deficit $1 - \sum E_{UV} / \sum B_{UV}$; Diploid gap reports resolved-allele 1000 Genomes single-pair deficit. Final column reports molecular pairs carrying an IEDB-confirmed positive viral $CD8^+$ T-cell epitope.

| Virus | Mol. pairs | Source pairs | HLA gap (%) | Diploid gap (%) | $B_{UV}/\mathbb{E}[B_{UV}]$ | $IEDB^+$ |
|---|---:|---:|---:|---:|---:|---:|
| HSV-1 | 15,430 | 11,520 | 12.9 | 7.4 | 0.910 | 141 |
| HSV-2 | 16,213 | 11,977 | 14.0 | 7.8 | 0.925 | 71 |
| VZV | 11,089 | 9,182 | 10.1 | 5.5 | 0.965 | 23 |
| EBV | 14,657 | 11,854 | 10.4 | 5.9 | 0.938 | 134 |
| HCMV | 21,751 | 17,422 | 9.5 | 5.4 | 0.915 | 204 |
| HHV-6B | 12,576 | 10,747 | 8.4 | 4.8 | 0.971 | 41 |
| KSHV | 12,218 | 9,886 | 9.1 | 5.3 | 0.966 | 12 |
| CVB4 | 591 | 390 | 17.9 | 11.2 | 1.005 | 4 |
| EVA71 | 640 | 425 | 16.3 | 9.1 | 0.987 | 0 |
| IAV (PR8) | 1,134 | 1,040 | 5.8 | 3.7 | 0.983 | 57 |
| SARS-CoV-2 | 2,866 | 1,954 | 26.4 | 14.1 | 0.984 | 923 |
| HPV-16 | 665 | 595 | 5.3 | 3.1 | 0.925 | 31 |

**Table S2. Sensitivity to peptide resemblance geometry and unfiltered whole-proteome discovery.** Comparison across four nine-mer resemblance rules in the 1,000-gene skin $\times$ 3-alphaherpesvirus benchmark and unfiltered whole-human-proteome (20,414 canonical proteins) $\times$ 12-virus central p3–p8 retrieval across 126 global HLA class I allotypes.

| Predictor | Resemblance rule | Mol. pairs | Source pairs | HLA gap (%) | $B_{UV}/\mathbb{E}[B_{UV}]$ |
|---|---|---:|---:|---:|---:|
| NetMHCpan 4.2 | Exact central p4–p7 | 37,780 | 32,679 | 12.5 | 0.927 |
| NetMHCpan 4.2 | Exact central p3–p8 | 266 | 326 | 2.6 | 0.940 |
| NetMHCpan 4.2 | Outer/anchors p1,p2,p8,p9 (control) | 189,966 | 99,418 | 25.3 | 0.944 |
| NetMHCpan 4.2 | Contact BLOSUM62 ($d \leq 4.5$) | 14,229 | 14,011 | 9.0 | 0.931 |
| MHCflurry 2.2 | Exact central p4–p7 | 83,135 | 55,779 | 12.9 | 0.935 |
| MHCflurry 2.2 | Exact central p3–p8 | 767 | 778 | 3.5 | 0.859 |
| MHCflurry 2.2 | Outer/anchors p1,p2,p8,p9 (control) | 240,352 | 111,052 | 21.2 | 0.950 |
| MHCflurry 2.2 | Contact BLOSUM62 ($d \leq 4.5$) | 29,903 | 23,987 | 9.3 | 0.921 |
| NetMHCpan 4.2 (20,414 proteins $\times$ 12 viruses) | Whole-proteome p3–p8 | 20,522 | 24,194 | 4.4 | 0.732 |
| MHCflurry 2.2 (20,414 proteins $\times$ 12 viruses) | Whole-proteome p3–p8 | 48,339 | 50,266 | 3.7 | 0.735 |

**Table S3. Assayed class I TCR cross-recognition benchmark across stratification tiers.** Evaluation of sequence-similarity rules across 202,630 IEDB receptor groups (11,800 same-TCR class I nine-mer pairs). Comparing row 2 (same-HLA controls) against row 3 (unrestricted controls) demonstrates how shared HLA groove anchors inflate full-peptide BLOSUM62 and p2/p9 anchor metrics unless HLA restriction is controlled.

| Evaluation tier | Pos. pairs | AUROC (cBLOSUM) | AUROC (full) | p4–p7 rec. (LR) | cBLOSUM rec. (LR) | p2,p9 LR |
|---|---:|---:|---:|---:|---:|---:|
| All same-TCR pairs vs. same-HLA | 11,800 | 0.936 | 0.933 | 35.56 (404.1) | 35.97 (327.0) | 5.17 |
| Divergent ($d_{\mathrm{H}} \geq 3$) vs. same-HLA | 2,184 | 0.670 | 0.647 | 1.33 (120.5) | 2.11 (150.1) | 1.47 |
| Divergent ($d_{\mathrm{H}} \geq 3$) vs. unrestricted | 2,184 | 0.685 | 0.726 | 1.33 (35.9) | 2.11 (52.7) | 3.93 |
| Human–nonhuman ($d_{\mathrm{H}} \geq 3$) vs. same-HLA | 439 | 0.652 | 0.600 | 0.46 (41.3) | 0.46 (32.5) | 1.23 |
| Verified CDR3$\beta$ vs. same-HLA | 1,307 | – | – | – | – | 1.21 |

**Table S4. Class I ligands eluted from six peripheral organs (PXD019643).** Unmodified standard-amino-acid nine-mer class I ligands re-extracted at PSM $q \leq 0.01$ in 51 W6/32 runs from 13 donors. Counts are distinct within each organ and may overlap between organs. The NetMHCpan archive filter excludes exact EL-positive, EL-background and binding-affinity records and any shared eight-mer with an EL-positive training peptide.

| Benign human tissue | Donors | Unique 9-mers | Exact EL train pos. | EL-filtered 9-mers | Retained (%) |
| --- | ---: | ---: | ---: | ---: | ---: |
| Brain | 11 | 5,103 | 3,652 | 774 | 15.2 |
| Colon | 7 | 7,401 | 6,080 | 843 | 11.4 |
| Lung | 11 | 15,974 | 12,628 | 2,017 | 12.6 |
| Muscle | 7 | 2,550 | 2,114 | 258 | 10.1 |
| Pancreas | 6 | 3,378 | 2,457 | 414 | 12.3 |
| Skin | 9 | 3,040 | 2,677 | 200 | 6.6 |

**Table S5. Allele Frequency Net Database (AFND) Hardy–Weinberg population coverage across 16 geographic regions.** Independent allele-frequency population coverage computed from official IEDB Population Coverage v3.0.2 / AFND tables across the 1,000-gene skin × 3-alphaherpesvirus benchmark (NetMHCpan 4.2, 126 allotypes) assuming within-locus Hardy–Weinberg equilibrium and cross-locus independence, confirming the continental HLA-A*02:01 single-pair retention drop-off outside Europe and North America (low Central America coverage reflects sparse AFND locus typing in IEDB v3.0.2).

| AFND geographic region | Source union HWE (%) | Fixed A*02:01 HWE (%) | A*02:01 union HWE (%) | Retained (%) |
| --- | ---: | ---: | ---: | ---: |
| World | 25.6 | 59.3 | 65.3 | 90.8 |
| Europe | 24.8 | 61.3 | 66.9 | 91.8 |
| North America | 24.8 | 59.5 | 65.3 | 91.1 |
| East Africa | 26.0 | 49.3 | 56.9 | 86.7 |
| West Africa | 25.1 | 47.8 | 55.3 | 86.5 |
| Central Africa | 24.5 | 44.4 | 52.3 | 85.0 |
| South Africa | 27.5 | 41.0 | 50.2 | 81.7 |
| North Africa | 25.5 | 50.9 | 58.0 | 87.8 |
| East Asia | 24.6 | 51.8 | 58.6 | 88.4 |
| Northeast Asia | 24.6 | 54.5 | 60.8 | 89.6 |
| Southeast Asia | 23.7 | 51.0 | 57.7 | 88.3 |
| South Asia | 25.8 | 45.6 | 53.5 | 85.3 |
| Southwest Asia | 24.4 | 52.8 | 59.3 | 89.0 |
| South America | 29.3 | 62.2 | 68.6 | 90.6 |
| Central America | 0.5 | 0.2 | 0.5 | 41.4 |
| West Indies | 14.5 | 42.8 | 47.7 | 89.7 |
| Oceania | 22.8 | 39.7 | 47.5 | 83.6 |

**Table S6. Sequence-independence disentanglement ladder and replication in measured HLA presentation.** Top rows decompose paired viral–human HLA redundancy across nested sequence-independence filters (1,000 skin genes × 3 alphaherpesviruses, 126 allotypes; HLA gap reports unweighted 126-allotype deficit). Bottom rows evaluate pooled breadth-matched conditional union ratios directly on experimentally measured monoallelic HLA class I mass spectrometry ligands (NetMHCpan training archive evaluated without predictor scores) and combinatorial ESCAPE-seq 50-HLA presentation ($E > 3.8$).

| Dataset / predictor | Independence filter | Units | HLA gap (%) | $B/\mathbb{E}[B]$ | Monte Carlo $p$ |
| --- | --- | ---: | ---: | ---: | ---: |
| NetMHCpan 4.2 (126 HLA) | Rung 1: All compatible 9-mer pairs | 7,967 | 12.5 | 0.927 | $p = 0.002$ |
| NetMHCpan 4.2 (126 HLA) | Rung 2: Single-gene / single-viral-protein unique | 4,316 | 10.1 | 0.942 | $p = 0.002$ |
| NetMHCpan 4.2 (126 HLA) | Rung 3: Non-overlapping windows ($\lvert\Delta\text{pos}\rvert \geq 9$) | 3,450 | 8.2 | 0.993 | $p = 0.002$ |
| NetMHCpan 4.2 (126 HLA) | Rung 4: Distant ($\lvert\Delta\text{pos}\rvert \geq 30$, $d_{\text{H}} \geq 6$) | 2,957 | 6.8 | 0.999 | $p = 0.43$ |
| MHCflurry 2.2 (126 HLA) | Rung 1: All compatible 9-mer pairs | 19,220 | 12.9 | 0.935 | $p = 0.002$ |
| MHCflurry 2.2 (126 HLA) | Rung 2: Single-gene / single-viral-protein unique | 10,869 | 10.5 | 0.944 | $p = 0.002$ |
| MHCflurry 2.2 (126 HLA) | Rung 3: Non-overlapping windows ($\lvert\Delta\text{pos}\rvert \geq 9$) | 8,785 | 8.4 | 0.995 | $p = 0.002$ |
| MHCflurry 2.2 (126 HLA) | Rung 4: Distant ($\lvert\Delta\text{pos}\rvert \geq 30$, $d_{\text{H}} \geq 6$) | 7,486 | 6.9 | 0.998 | $p = 0.13$ |
| Monoallelic MS (141 HLA) | All unique-protein eluted 9-mers | 8,821 | — | 0.968 | $p = 0.002$ |
| Monoallelic MS (141 HLA) | Non-overlapping ($\lvert\Delta\text{pos}\rvert \geq 9$, $d_{\text{H}} \geq 6$) | 8,704 | — | 0.977 | $p = 0.002$ |
| Monoallelic MS (141 HLA) | Distant ($\lvert\Delta\text{pos}\rvert \geq 30$, $d_{\text{H}} \geq 6$) | 8,446 | — | 0.981 | $p = 0.002$ |
| Monoallelic MS ($\geq 500$ lig.) | High-depth alleles, non-overlapping | 8,586 | — | 0.976 | $p = 0.002$ |
| Monoallelic MS (supertypes) | Collapsed to HLA supertypes ($\lvert\Delta\text{pos}\rvert \geq 9$) | 8,704 | — | 0.972 | $p = 0.002$ |
| ESCAPE-seq (50 HLA) | Wild-type human proteins (all 9-mers) | 49 | 43.7 | 0.946 | $p = 0.002$ |
| ESCAPE-seq (50 HLA) | Wild-type human ($d_{\text{H}} \geq 5$) | 49 | 42.7 | 0.961 | $p = 0.006$ |
| ESCAPE-seq (50 HLA) | Oncogenic driver proteins (all 9-mers) | 50 | 43.6 | 0.906 | $p = 0.002$ |
| ESCAPE-seq (50 HLA) | Oncogenic driver ($d_{\text{H}} \geq 5$) | 50 | 41.0 | 0.975 | $p = 0.054$ |

**Table S7. Retrospective equal-budget candidate-selection benchmark across three experimental regimes.** For each antigen and synthesis budget $m \in \{1, 2, 3, 4\}$, selection rules choose $m$ candidate nine-mers using sequence predictions alone within each eligible catalog and are scored on genotype-projected or specimen-level donor coverage: human-cell engineered 50-HLA ESCAPE-seq projected onto 2,693 1000 Genomes genotypes ($n = 49$ driver genes and $n = 48$ wild-type genes with $\geq 6$ assayed 9-mers and $\geq 1$ measured hit), archived NetMHCpan 4.2 EL-positive eight-mer-filtered autopsy tissue shotgun immunopeptidomics (PXD019643, $n = 675$ genes across 13 typed donors), and IEDB confirmed positive viral $CD8^+$ T-cell pools ($n = 79$ viral proteins). Paired $p$-values compare diploid submodular vs. top-score selection via 2,000 gene-cluster bootstrap resamples ($0/2,000$ reported as $p < 0.001$).

| Experimental benchmark | $m$ | Top-Score (%) | A*02:01 (%) | Allele-Greedy (%) | Diploid Submod. ($\Delta$ pp) | Boot. $p$ |
|---|---|---|---|---|---|---|
| ESCAPE-seq 50-HLA gene pools (NetMHCpan) | 1 | 46.1 | 49.7 | 49.5 | 48.8 (+2.73) | $p = 0.382$ |
| ESCAPE-seq 50-HLA gene pools (NetMHCpan) | 2 | 63.8 | 64.5 | 69.5 | 66.3 (+2.47) | $p = 0.315$ |
| ESCAPE-seq 50-HLA gene pools (NetMHCpan) | 3 | 71.6 | 73.5 | 75.2 | 75.4 (+3.75) | $p = 0.041$ |
| ESCAPE-seq 50-HLA gene pools (NetMHCpan) | 4 | 75.1 | 76.5 | 80.9 | 80.6 (+5.50) | $p < 0.001$ |
| ESCAPE-seq 50-HLA gene pools (MHCflurry) | 1 | 44.4 | 48.3 | 49.3 | 49.9 (+5.45) | $p = 0.115$ |
| ESCAPE-seq 50-HLA gene pools (MHCflurry) | 2 | 61.1 | 63.4 | 66.0 | 65.7 (+4.57) | $p = 0.041$ |
| ESCAPE-seq 50-HLA gene pools (MHCflurry) | 3 | 70.0 | 69.9 | 75.4 | 74.5 (+4.49) | $p = 0.026$ |
| ESCAPE-seq 50-HLA gene pools (MHCflurry) | 4 | 75.1 | 75.4 | 79.7 | 79.8 (+4.73) | $p = 0.005$ |
| ESCAPE-seq 50-HLA WT ($n = 48$, NetMHCpan) | 1 | 41.7 | 41.8 | 42.2 | 43.6 (+1.90) | $p = 0.453$ |
| ESCAPE-seq 50-HLA WT ($n = 48$, NetMHCpan) | 2 | 59.5 | 59.6 | 60.7 | 60.9 (+1.41) | $p = 0.338$ |
| ESCAPE-seq 50-HLA WT ($n = 48$, NetMHCpan) | 3 | 69.0 | 69.0 | 68.7 | 69.6 (+0.63) | $p = 0.632$ |
| ESCAPE-seq 50-HLA WT ($n = 48$, NetMHCpan) | 4 | 73.3 | 73.3 | 74.7 | 74.9 (+1.64) | $p = 0.072$ |
| Archived PXD019643 EL filter ($n = 675$) | 1 | 1.08 | 0.44 | 0.97 | 0.79 (−0.30) | $p = 0.029$ |
| Archived PXD019643 EL filter ($n = 675$) | 2 | 1.85 | 0.83 | 1.69 | 1.47 (−0.38) | $p = 0.010$ |
| Archived PXD019643 EL filter ($n = 675$) | 3 | 2.48 | 1.03 | 2.47 | 2.05 (−0.43) | $p = 0.005$ |
| Archived PXD019643 EL filter ($n = 675$) | 4 | 2.97 | 1.31 | 2.96 | 2.77 (−0.21) | $p = 0.070$ |
| IEDB viral T-cell ($n = 79$) | 1 | 12.6 | 15.9 | 15.1 | 15.2 (+2.67) | $p = 0.085$ |
| IEDB viral T-cell ($n = 79$) | 2 | 23.6 | 22.2 | 22.7 | 22.3 (−1.34) | $p = 0.166$ |
| IEDB viral T-cell ($n = 79$) | 3 | 27.8 | 25.0 | 26.3 | 27.0 (−0.81) | $p = 0.230$ |
| IEDB viral T-cell ($n = 79$) | 4 | 30.5 | 27.6 | 29.7 | 30.2 (−0.32) | $p = 0.654$ |
| Four-peptide sensitivity (equal weight per gene). Dashes indicate unreported fields. | | | | | | |
| Single mutation, NetMHCpan ($n = 157$) | 4 | 74.46 | – | 74.70 | 74.72 (+0.256) | – |
| Single mutation, MHCflurry ($n = 157$) | 4 | 74.05 | – | 73.23 | 73.76 (−0.293) | – |
| Training-filtered genes, MHCflurry ($n = 46$) | 4 | 76.33 | – | 77.30 | 78.03 (+1.702) | – |

**Table S8. Classical-HLA-verified TCR cross-recognition benchmark against adapted CrossDome-style physicochemical scoring.** Evaluation on official IEDB clone-level receptor records restricted to exact shared CDR3$\beta$ (or paired CDR3$\alpha\beta$) sequences, classical human HLA-A/B/C restriction, and $d_{\mathrm{H}} \geq 3$ against unlabeled sampled same-HLA background epitope pairs (symmetrized BLOSUM comparators). Parentheses report clones (second column) and enrichment over sampled same-HLA background expectation at the 0.1% sampled background quantile (last two columns).

| Verified TCR tier | Pairs (clones) | Full BLOSUM | cBLOSUM | CrossDome | CD-Contact |
|---|---|---|---|---|---|
| All exact-CDR3$\beta$ + classical HLA ($d_{\mathrm{H}} \geq 3$) | 1,307 (251) | 0.727 | 0.749 | 0.814 (132.6×) | 0.804 (146.9×) |
| Natural organisms only, exact-CDR3$\beta$ ($d_{\mathrm{H}} \geq 3$) | 711 (169) | 0.703 | 0.764 | 0.820 (86.3×) | 0.829 (121.0×) |
| Paired CDR3$\alpha\beta$ + classical HLA ($d_{\mathrm{H}} \geq 3$) | 833 (101) | 0.814 | 0.865 | 0.890 (190.2×) | 0.897 (212.5×) |
| Verified natural human–pathogen ($d_{\mathrm{H}} \geq 3$) | 127 (50) | 0.676 | 0.696 | 0.759 (15.6×) | 0.761 (63.0×) |
| Hits at the nominal 0.1% background quantile (unweighted and contact scores in the last two columns) | | | | | |
| Original background | 127 | – | – | 2/127 | 8/127 |
| Reweighted HLA proportions | 127 | – | – | 0/127 | 3/127 |
| Reweighted, supported allotypes | 126 | – | – | 0/126 | 3/126 |
| Original threshold, paired chains in one study | 44 | – | – | 1/44 | 6/44 |

**Table S9. Exact Kitagawa ratio decomposition of unconditioned bundle-null bias across six 24-allotype benchmark runs (Theorem 1).** Observed incidence-weighted HLA replacement burden ($T^{\text{obs}}$) is decomposed against an unconditioned feature-matched bundle-shuffling null ($T^{\text{null}}$) into candidate-clustering opportunity composition ($\sum_k \bar{T}_k \Delta\omega_k$) and within-stratum complementarity ($\sum_k \bar{\omega}_k \Delta T_k$). Conditioning on candidate multiplicity via degree-preserving Curveball randomization ($T^{\text{CB}}$, with $T^{\text{obs}} - T^{\text{CB}}$ in parentheses) or breadth-matched conditional sampling ($B_{UV}/\mathbb{E}[B_{UV}^{\text{cond}}]$) eliminates row-multiplicity clustering shifts between singleton and multi-candidate strata, recovering intra-protein motif redundancy across the five primary runs alongside a small, non-significant deficit in the stricter p3–p8 central38 sensitivity.

| 24-allotype benchmark configuration | $T^{\text{obs}}$ (%) | $T^{\text{null}}$ (%) | Comp. (pp) | Rate (pp) | $T^{\text{CB}}$ (%) | $B_{UV}/\mathbb{E}[B_{UV}^{\text{cond}}]$ |
| --- | --- | --- | --- | --- | --- | --- |
| NetMHCpan 4.2 (1,000 skin genes, 24 allotypes) | 10.29 | 9.56 | +0.79 | −0.06 | 11.84 (−1.55) | 0.936 ($p = 0.002$) |
| MHCflurry 2.2 (1,000 skin genes, 24 allotypes) | 10.30 | 10.17 | +0.29 | −0.15 | 12.25 (−1.95) | 0.934 ($p = 0.002$) |
| NetMHCpan 4.2 (500 skin genes, 24 allotypes) | 8.57 | 8.01 | +0.61 | −0.06 | 10.53 (−1.97) | 0.911 ($p = 0.002$) |
| NetMHCpan 4.2 (2,000 skin genes, 24 allotypes) | 11.19 | 10.58 | +0.62 | −0.02 | 12.72 (−1.53) | 0.941 ($p = 0.002$) |
| NetMHCpan 4.2 (complexity-filtered, 24 allotypes) | 8.48 | 7.76 | +0.72 | +0.00 | 8.89 (−0.40) | 0.971 ($p = 0.002$) |
| NetMHCpan 4.2 (1,000 skin, p3–p8 central38 sensitivity) | 2.51 | 1.12 | +1.54 | −0.16 | 2.60 (−0.09) | 0.988 ($p = 0.94$) |

**Table S10. Population stratification, residualized MS trimming correlations, and exploratory scenario projections across polymorphic *ERAP1* and *ERAP2*. Panel A:** 1000 Genomes Phase 3 ($n = 2,504$ overlapping typed donors; replicated in $n = 2,568$ high-coverage NYGC genomes, 0/736 within-population associations at $q < 0.05$) superpopulation frequencies of *ERAP2*-null homozygotes (rs2248374 G|G), *ERAP1* Hap10 and Hap2 allotypes, HLA-A*02:01 carriers, joint HLA-A*02:01$^+$ & *ERAP2*$^+$ carriage, and exploratory projected single-pair HLA-A*02:01 reach ($n = 1,429$ skin–alphaherpesvirus source pairs) before and after MS-calibrated *ERAP1/ERAP2* survival weighting. **Panel B:** Residualized one-way intraclass correlation (ICC) across strictly non-overlapping sibling nine-mers (and 8–14-mers) in four isogenic MS cohorts alongside empirical protein retention ($\geq 1$ retained non-depleted nine-mer) for $k \geq 3$ multi-ligand proteins as panel size grows from $m = 1$ to $m = 3$ (tabulating the six single-enzyme perturbations and the clonal drift control; the 721.221-B*51:01 double-knockout versus wild-type contrast is shown in Figure 4C,D).

**A. 1000 Genomes Phase 3 *ERAP1/ERAP2* stratification & exploratory HLA-A*02:01 reach ($0/744$ within-pop. $q < 0.05$)**

| Superpop. ($n$) | *ERAP2*$^{-/-}$ | Hap10 carr. | Hap2 AF | A*02:01$^+$ | A*02:01$^+$ & *ERAP2*$^+$ | HLA-only | Calib. joint |
| --- | --- | --- | --- | --- | --- | --- | --- |
| EUR (503) | 26.8% | 40.0% | 14.4% | 52.1% | 39.36–39.96% | 62.5% | 23.1% |
| AMR (347) | 34.9% | 23.9% | 22.6% | 39.8% | 22.48–23.05% | 61.1% | 22.7% |
| EAS (504) | 28.2% | 11.5% | 42.6% | 14.9% | 11.11–11.51% | 50.7% | 18.8% |
| AFR (661) | 37.7% | 7.0% | 28.1% | 21.9% | 13.77–14.22% | 46.1% | 17.1% |
| SAS (489) | 28.0% | 12.3% | 18.4% | 6.7% | 4.29–4.50% | 40.7% | 15.0% |
| Pooled ($2,504$) | 31.3% | 17.9% | 25.6% | 26.1% | 17.73–18.17% | 51.3% | 19.0% |

**B. Isogenic *ERAP1/ERAP2* MS non-overlapping sibling correlations & multi-peptide protein retention**

| Isogenic MS cohort | Prot. (8–14/9) | ICC($y_{\text{resid}}$) (8–14/9) | 9-mer $p$ | $\geq$ 10-mer OR ($p$) | 9-mer $m{=}1{\to}2{\to}3$ (%) |
| --- | --- | --- | --- | --- | --- |
| A-375 melanoma Hap10 vs. Hap2 (PXD066752) | 202 / 140 | −0.001 / +0.071 | 0.298 | 2.51 ($7.4 \times 10^{-6}$) | $71.9 \to 93.8 \to 96.9$ ($n = 32$) |
| HAP1 *ERAP1*-KO vs. WT (PXD056426) | 1,285 / 736 | +0.018 / +0.031 | 0.234 | 4.76 ($< 10^{-99}$) | $42.0 \to 59.1 \to 67.4$ ($n = 970$) |
| 721.221-B*51:01 *ERAP1*-KO (PXD012348) | 130 / 70 | −0.035 / −0.057 | 0.602 | 2.82 ($6.8 \times 10^{-7}$) | $50.0 \to 75.0 \to 87.5$ ($n = 8$) |
| 721.221-B*51:01 *ERAP2*-KO (PXD012348) | 124 / 76 | +0.096 / +0.093 | 0.408 | 2.34 ($5.1 \times 10^{-3}$) | $90.0 \to 90.0 \to 90.0$ ($n = 10$) |
| 721.221-B*51:01 DKO c1 vs. c19 (ctrl) | 131 / 71 | +0.296 / +0.096 | 0.450 | 1.07 (0.856) | — |
| SILAC W6/32 *ERAP2*-KO (PXD024109) | 1,985 / 704 | +0.061 / +0.047 | 0.082 | 1.30 ($1.1 \times 10^{-6}$) | $74.7 \to 90.5 \to 97.9$ ($n = 241$) |
| SILAC A*29:02 *ERAP2*-KO (PXD024109) | 316 / 202 | +0.084 / +0.088 | 0.128 | 0.95 (0.673) | $95.0 \to 100.0 \to 100.0$ ($n = 40$) |

**Table S11. Per-allotype empirical rank equalization versus raw percentile thresholds across HLA class I loci and 1000 Genomes superpopulations.** **Panel A:** Mean Kullback–Leibler motif information content (bits), uncalibrated binder fraction at raw percentile $\leq 2.0\%$, and exact per-allotype empirical rank-equalized binder count ($\tilde{R}_{a,p} \leq 2.0\%$, locking every allotype to 41,957 binders across 2,097,831 nine-mers) across 35 *HLA-A*, 62 *HLA-B*, and 29 *HLA-C* allotypes. **Panel B:** Comparison of single-pair HLA-A*02:01 diploid presentation coverage ($\underline{\pi}_P$, $[\underline{\pi}_P, \overline{\pi}_P]$) and source-union retention across 2,693 1000 Genomes donors before and after removing *HLA-C* binder inflation via per-allotype rank equalization.

**A. Locus-level motif specificity and binder-rate calibration across 2,097,831 nine-mers**

| Locus ($n$ allotypes) | Mean KL bits | NetMHCpan raw $\leq 2\%$ | NetMHCpan eq. cutoff | MHCflurry raw $\leq 2\%$ | MHCflurry eq. cutoff | Equalized binders |
| --- | ---: | ---: | ---: | ---: | ---: | ---: |
| *HLA-A* (35) | 3.96 | 3.84% (80,653) | 0.95% | 5.43% (113,891) | 0.84% | 2.00% (41,957) |
| *HLA-B* (62) | 3.95 | 4.31% (90,446) | 0.87% | 5.66% (118,809) | 0.89% | 2.00% (41,957) |
| *HLA-C* (29) | 2.88 | 5.35% (112,209) | 0.70% | 10.85% (227,681) | 0.41% | 2.00% (41,957) |

**B. Continental single-pair HLA-A*02:01 diploid coverage: rank-equalized vs. uncalibrated NetMHCpan 4.2**

| Superpop. ($n$) | Eq. A*02:01 $\underline{\pi}_P$ | Eq. upper $\overline{\pi}_P$ | Eq. union $\underline{\pi}_P$ | Eq. retained | Raw A*02:01 $\underline{\pi}_P$ | Raw retained |
| --- | ---: | ---: | ---: | ---: | ---: | ---: |
| EUR (529) | 56.7% | 62.2% | 59.3% | 95.7% | 63.5% | 91.9% |
| AMR (373) | 54.5% | 65.8% | 57.0% | 95.5% | 62.5% | 91.8% |
| EAS (536) | 41.4% | 53.1% | 44.5% | 93.1% | 52.9% | 88.7% |
| AFR (712) | 36.4% | 50.3% | 40.0% | 90.9% | 48.0% | 85.8% |
| SAS (543) | 29.6% | 40.4% | 33.6% | 88.1% | 42.4% | 82.9% |
| Pooled (2,693) | 42.5% | 53.3% | 45.7% | 92.9% | 53.6% | 89.2% |

**Table S12. Thirteen non-redundant human MHC class I nine-mer TCR–pMHC ternary crystal structures analyzed for atomic contact geometry.** All 13 structures were retrieved in mmCIF format from the RCSB Protein Data Bank, deduplicated to one complex per unique nine-mer peptide, and parsed for $< 4.5$ Å all-heavy-atom and side-chain-only intermolecular contacts between peptide positions P1–P9 and the MHC class I heavy chain versus $\alpha\beta$ TCR chains (Figure 1A and STAR Methods). Note that 1AO7 presents HTLV-1 Tax and 2BNR presents NY-ESO-1; 1MI5 (*HLA-B*08:01*) exemplifies a non-canonical P3/P5 primary anchor motif.

| PDB ID | HLA allele | Peptide (9-mer) | Antigen source | TCR | Resolution (Å) |
| --- | --- | --- | --- | --- | ---: |
| 1AO7 | *HLA-A*02:01* | `LLFGYPVYV` | HTLV-1 Tax | A6 | 2.60 |
| 1MI5 | *HLA-B*08:01* | `FLRGRAYGL` | EBV EBNA3A | LC13 | 2.50 |
| 1OGA | *HLA-A*02:01* | `GILGFVFTL` | Influenza A M1 | JM22 | 1.40 |
| 2BNR | *HLA-A*02:01* | `SLLMWITQC` | NY-ESO-1 | 1G4 | 1.90 |
| 3GSN | *HLA-A*02:01* | `NLVPMVATV` | HCMV pp65 | RA14 | 2.80 |
| 3O4L | *HLA-A*02:01* | `GLCTLVAML` | EBV BMLF1 | AS01 | 2.54 |
| 3QDJ | *HLA-A*02:01* | `AAGIGILTV` | MART-1(27–35) | DMF5 | 2.30 |
| 5NME | *HLA-A*02:01* | `SLYNTVATL` | HIV-1 Gag | 868 | 2.94 |
| 6MTM | *HLA-B*37:01* | `FEDLRVLSF` | Influenza A NP338 | EM2 | 3.00 |
| 6VMX | *HLA-B*07:02* | `RPPIFIRRL` | EBV EBNA3A | HD14 | 3.10 |
| 7NME | *HLA-A*24:02* | `QLPRLFPLL` | Human/synthetic | 4C6 | 2.20 |
| 8CX4 | *HLA-B*27:05* | `LRVMMLAPF` | *E. coli* YeiH | AS8.4 | 2.20 |
| 8GON | *HLA-A*02:01* | `RLQSLQIYV` | SARS-CoV-2 Spike S2 | RLQ7 | 2.60 |
